# Early gene expression during poliovirus infection and its dependence on inoculum preparation: A cautionary tale

**DOI:** 10.64898/2026.12.09.772717

**Authors:** Joshua R. Nielsen, David Aponte-Díaz, Mohamad Sotoudegan, Tongjia Ella Kang, Brent E. Allman, Claus O. Wilke, Craig E. Cameron

## Abstract

Variation in host gene expression between cells influences how readily each supports viral infection. We asked which genes respond within minutes of poliovirus exposure and whether these genes are also elevated later. We used single-cell RNA sequencing to profile cells exposed to a conventional poliovirus inoculum with guanidine hydrochloride, which permitted translation of the incoming genome while blocking replication. By 30 min, cells exposed to the inoculum showed a distinct transcriptomic profile compared with mock cells. *FOS*, *JUN*, *EGR1*, and *IER2* were strongly induced, with substantial variation among cells. Several lipid metabolism-related transcripts also increased before genome replication. All four immediate-early genes were elevated in an independent 6-h experiment, with the *FOS* increase evident after matching total captured RNA counts. Some host transcripts varied with cell-associated viral RNA. We observed little coordinated induction of interferon-stimulated genes. The inoculum induced *FOS* and *EGR1* in cells lacking the poliovirus receptor. Uninfected producer-cell lysates induced all four genes. Conventional inoculum elicited a larger *FOS* response than supernatant collected during nonlytic release. In a separate experiment, FOS knockout reduced infectious yield approximately tenfold, slowed the rise in reporter fluorescence after onset, and altered several virus-induced membrane profiles. Of 32 assessable studies in our survey of 41 enterovirus RNA-sequencing reports, only seven documented both the producer system and the harvested material. None documented a matched producer-cell control. Material accompanying virus can therefore induce a proviral host factor. These findings expose a reporting gap that may hinder interpretation and reproducibility of host gene-expression responses to infection.

**Importance:** Material accompanying virus in the inoculum can change host gene expression. A conventional poliovirus stock induced four immediate-early genes within 30 min. *FOS* and *EGR1* induction did not require the poliovirus receptor, and uninfected producer-cell lysates induced all four genes. Cells lacking FOS produced approximately one-tenth as much infectious virus as wild-type cells and had altered virus-induced membranes. Material delivered with virus can therefore activate a gene that supports its multiplication. This study adds to the examples of inoculum-induced gene expression and identifies a reporting gap. Only seven of 32 assessable enterovirus RNA-sequencing studies documented both the producer system and the harvested material. None documented a matched producer-cell control. Reporting inoculum preparation and the material given to control cells is essential to interpreting host responses and reproducing the conditions under which infection is established.

## Introduction

Cells in the same culture do not support viral infection in the same way. Even genetically identical cells exposed to the same poliovirus (PV) inoculum can differ in how soon infection becomes detectable, how rapidly viral RNA accumulates, how much infectious virus they produce, and the extent of cytopathic effect (1, 2, 3). Our microfluidic platforms reveal this variation by following fluorescent reporter-virus infection in individual cells (**Fig. 1A–D**). A small fraction of early, bright cells can dominate the first detectable signal from a culture (**Fig. 1E and F**). When two viruses expressing different fluorescent proteins infect the same cell, the times at which their reporters first become detectable are strongly correlated (**Fig. 1G**) (1). This correlation implicates the shared host cell in infection timing. Differences in gene expression create cellular states with different capacities to support this step. Identifying the responsible mRNAs and gene products is the next problem.

**Figure 1.**
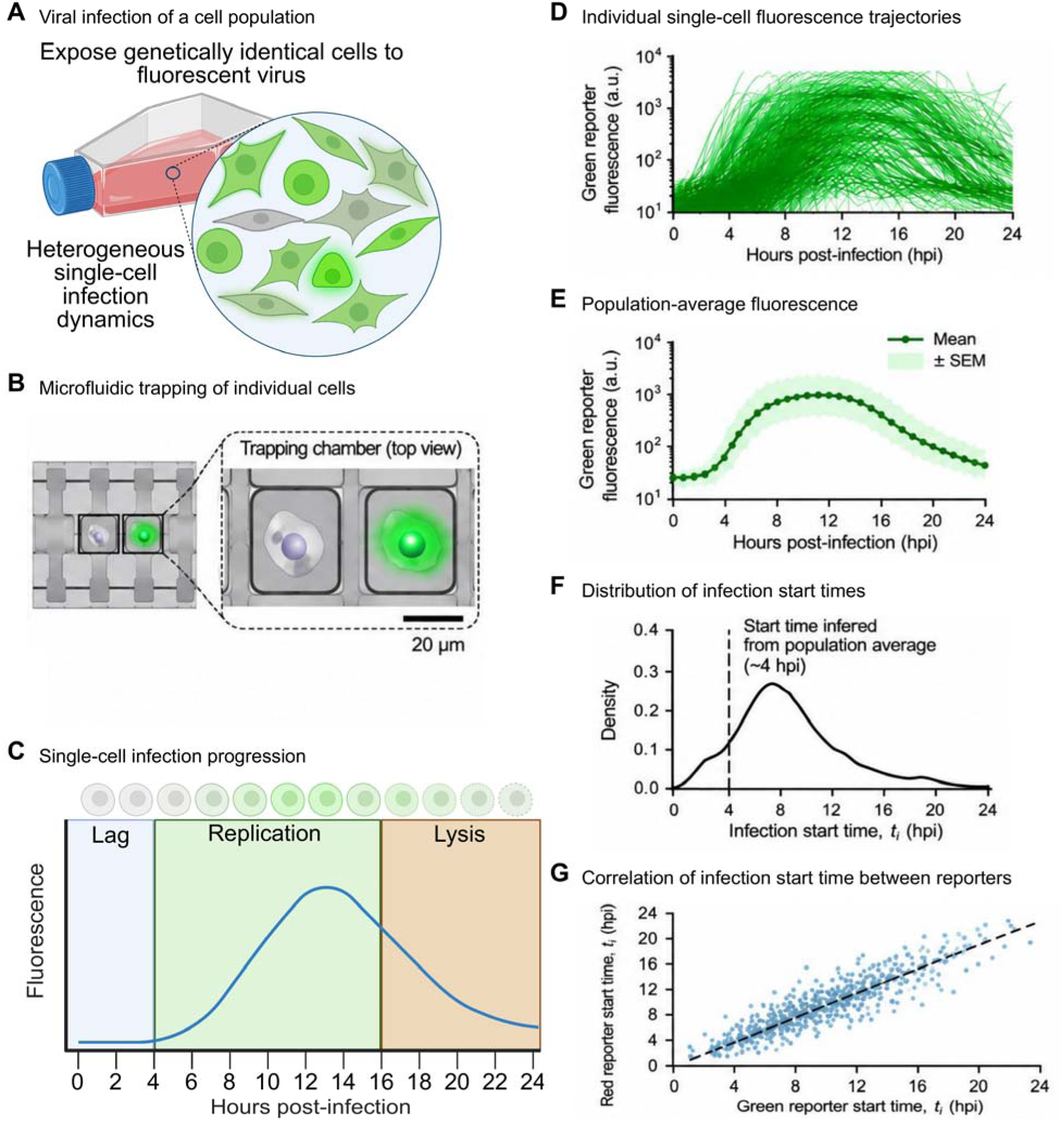
Single-cell measurements reveal variation in the course of PV infection. **(A)** Genetically identical cells exposed to the same reporter virus can differ in the time to first detectable reporter fluorescence, the rate at which fluorescence rises, the peak intensity, and the time of lysis. **(B)** The microfluidic platform isolates virus-exposed cells and follows reporter fluorescence in each cell by automated time-lapse microscopy. **(C)** A representative fluorescence trajectory separates three intervals. The lag (t_i_) precedes detectable reporter fluorescence. The interval labeled replication (t_j_) extends from reporter onset to peak fluorescence. The interval labeled lysis (t_k_) follows the peak as fluorescence declines. **(D)** Reporter trajectories for individual cells, with one line per cell. **(E)** The population average of the trajectories in panel D. **(F)** A kernel density estimate of the individual reporter-onset times. **(G)** Reporter-onset times for two polioviruses encoding different fluorescent proteins in the same cell. In cells where one reporter appears early, the other tends to appear early as well. The correlated onset times implicate the shared host cell in determining when reporter expression becomes detectable. The microfluidic platform and single-cell kinetic measurements have been described previously (1, 2, 3). Panels D–G show data from reference 1. Panel A: Created in BioRender. Nielsen, J. (2026) https://BioRender.com/xgr5o2z. Panel C: Created in BioRender. Nielsen, J. (2026) https://BioRender.com/1k2t9t1. Cell counts and numbers of independent experiments for panels D–G are reported in our original single-cell study (Guo et al., Cell Reports, 2017) (1).

RNA sequencing requires sacrificing the cell, so relating a transcriptome to an individual infection requires collecting RNA after recording its kinetics. During this interval, poliovirus inhibits host transcription and translation (4), and early RNAs may disappear. Before connecting infection kinetics to the RNAs, proteins, and lipids in the same cell, we therefore asked which genes respond within minutes of exposure and whether those genes are also elevated hours later.

Published enterovirus studies show that host responses can begin early, that selected genes continue to be transcribed as overall host transcription declines, and that responses differ among individual cells (4, 5, 6, 7, 8). A poliovirus microarray study measured newly synthesized host RNA over a 0.5–2.5-h labeling interval (4), and a targeted PCR array detected changes at 30 min after enterovirus A71 (EV-A71) exposure (7). These studies leave unresolved how much individual cells differ during the earliest response, whether early-responsive genes can also be identified later, and whether the inducing signal comes from the virus or material delivered with it.

Guanidine hydrochloride (GuHCl) inhibits the viral 2C protein, blocking genome replication while permitting translation of the incoming genome (9, 10). A second compound, 5-(3,4-dichlorophenyl)methylhydantoin, referred to here as hydantoin, also targets 2C. At the concentration used to inhibit virion assembly, genome translation and replication proceed, but infectious particle production is blocked (10, 11). The two conditions therefore permit us to examine host responses before genome replication and after replication has occurred with virion assembly blocked.

We exposed cells to the conventional poliovirus inoculum used in our single-cell infection experiments, a clarified lysate of infected cells prepared by an established method (12), and collected samples for single-cell RNA sequencing (**Fig. 2A**). We examined cells at 30, 60, and 90 min with GuHCl present and after its removal at 60 min. A separate experiment examined cells at 6 h in hydantoin.

**Figure 2.**
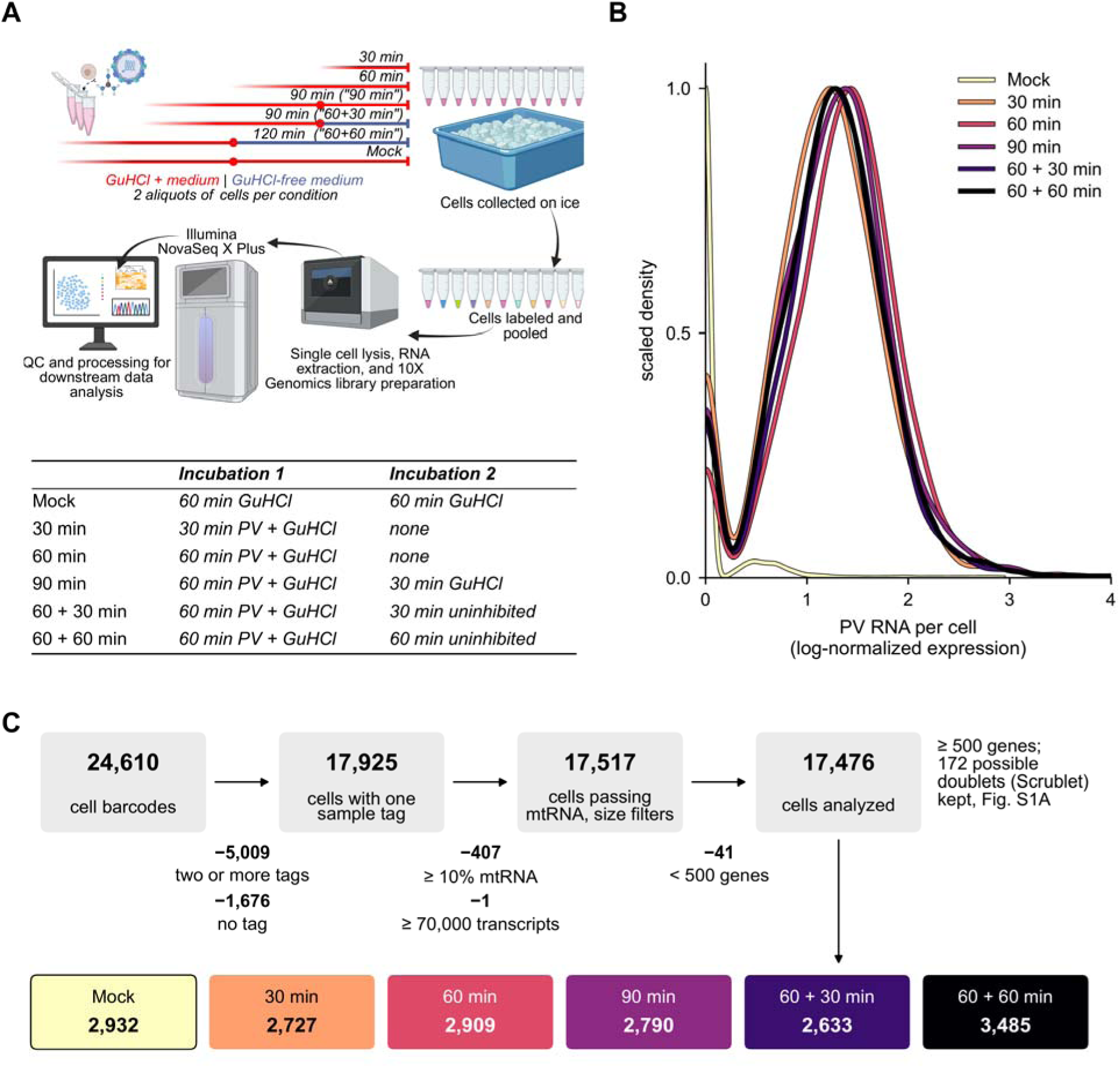
Experimental design and recovery of single-cell RNA profiles early after PV exposure. **(A)** HAP1 cells were exposed to PV-miRFP670nano3 in suspension with 3 mM guanidine hydrochloride (GuHCl). GuHCl permits translation of the incoming genome while blocking genome replication. Cells were collected at 30, 60, or 90 min with GuHCl present throughout. In parallel samples, GuHCl was removed at 60 min and cells were collected 30 or 60 min later, designated 60+30 and 60+60. Mock tubes received medium containing 3 mM GuHCl without virus stock. Cells collected after 60 min underwent the same medium change, including mock samples. Each condition comprised two samples drawn from a common cell suspension. Cells were collected on ice, tagged for sample multiplexing, pooled for 10x Genomics 3′ gene-expression library preparation, and sequenced on a NovaSeq X Plus. The table beneath the schematic gives the incubations for each condition. Panel A: Created in BioRender. Nielsen, J. (2026) https://BioRender.com/19wsf98. **(B)** Distributions of log-normalized PV RNA per cell. Each condition’s density curve is scaled to a peak of 1. **(C)** Processing and quality-control steps, with the number of cell-associated barcodes or cells remaining after each step. The sample tag identifies the condition from which each cell came. The final analysis contains 17,476 cells.

## Results

### Recovery of single-cell RNA profiles early after PV exposure

We first asked which changes in host RNA were evident by 30 min, our earliest collection. We grew HAP1 cells with minimal internal passaging and exposed them in bulk to a PV reporter stock and collected separate samples for single-cell RNA sequencing (scRNA-seq) (**Fig. 2A**). Each of six conditions was represented by two tubes of cells from a common starting suspension, with approximately 1,500 cells per sample targeted for analysis. We collected cells at 30, 60, and 90 min with genome replication blocked by guanidine hydrochloride (GuHCl). In parallel samples, we removed GuHCl at 60 min and collected cells 30 or 60 min later (60+30 and 60+60, respectively). Mock cells received medium containing 3 mM GuHCl without virus stock and underwent the same handling and medium change. Exposed groups yielded more cell-associated PV RNA than mock (**Fig. 2B**).

Unique molecular identifiers (UMIs) label captured RNA molecules for counting. Possible doublets (0.98%) were retained because their exclusion preserved selection of *FOS*, *JUN*, *EGR1*, and *IER2* (**Fig. S1A**). Early profiles with ≥10% mitochondrial RNA were excluded; at 6 h, more PV-exposed profiles exceeded this threshold with hydantoin than GuHCl (**Fig. S1B–D**). Because we pooled mock cells with exposed cells before droplet generation, free PV RNA in the pooled suspension could be captured with a mock cell. The PV RNA recovered from mock cells therefore provided a reference for ambient viral RNA, and we removed 41 barcodes for cells with fewer than 500 detected genes (**Fig. S2A–B**). After filtering, we retained 17,476 cells, with both samples represented in every condition (**Fig. 2C** and **Fig. S1E**).

### Four immediate-early genes respond within 30 min of PV exposure

An increase in RNA measured across a culture can have two sources. A transcript may be detectable in a larger fraction of cells, and the cells in which it is detected may yield more molecules of that transcript. To capture both contributions, we calculated area under the curve (AUC) for cells ordered by the normalized abundance of a given transcript for each condition. Counts were normalized to total captured UMIs, including PV, before this calculation. We expressed the AUC per 1,000 cells to account for differences in the number of cells recovered (**Fig. 3A and B** and **Fig. S3A**).

**Figure 3.**
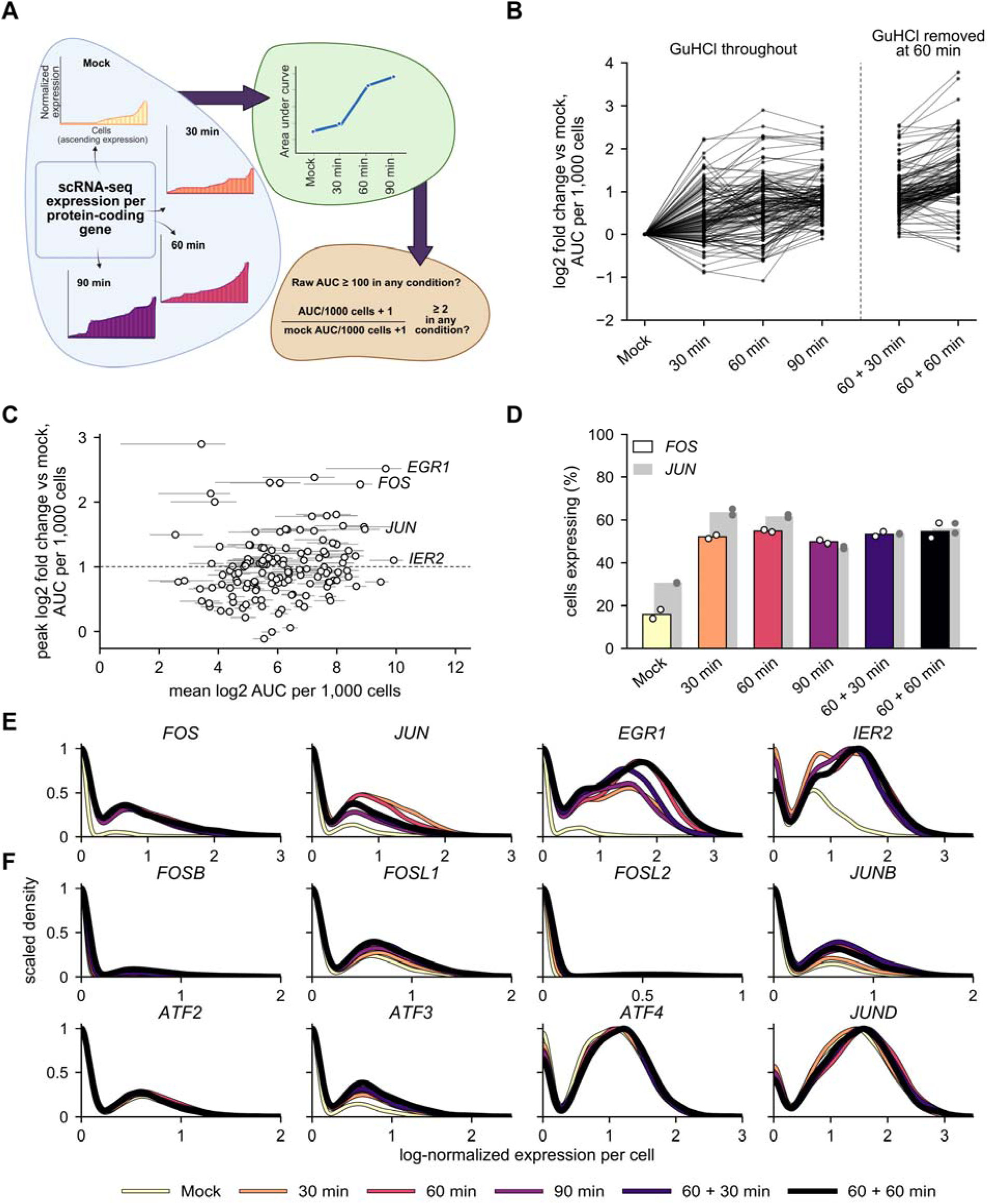
Four immediate-early transcripts are elevated by 30 min after inoculum exposure. **(A)** Workflow for identifying genes that respond to PV inoculum exposure. For each gene, we ordered the cells within a condition by normalized expression and calculated the area under the resulting curve. This area under the curve (AUC) increases when the transcript is detected in more cells, when its normalized abundance increases in cells where it is detected, or both. Expressing AUC per 1,000 cells accounts for differences in the number of cells recovered. Genes were selected if raw AUC reached 100 in at least one condition and the absolute pseudocount-adjusted log_2_ fold change relative to mock reached 1 in at least one exposed condition. On the log_2_ scale, 1 indicates a twofold increase and −1 a twofold decrease. The 142 induced or bidirectional genes are shown here. Reduced genes are examined in **Fig. S3**. **(B)** Fold changes in AUC per 1,000 cells relative to mock. **(C)** The largest log_2_ fold change over the 30-, 60-, and 90-min collections for each of the 142 modeled genes, plotted against mean log_2_ AUC per 1,000 cells. Selected genes are labeled. **(D)** Percentage of cells with at least one detected UMI for *FOS* or *JUN* in each condition. **(E)** Per-cell expression distributions for *FOS*, *JUN*, *EGR1*, and *IER2*. **(F)** Corresponding distributions for other basic leucine zipper transcription factor genes. Expression was normalized to 10,000 UMIs per cell using total counts across all features, including PV, and log-transformed. The two samples per condition were pooled for the density plots. Each curve’s maximum density was scaled to 1, allowing the positions and shapes of the distributions to be compared. Panel A: Created in BioRender. Nielsen, J. (2026) https://BioRender.com/vizq904.

We selected protein-coding genes with a raw AUC of at least 100 in one or more conditions and a pseudocount-adjusted change of at least twofold in either direction relative to mock. How often would two tubes from the same condition differ enough to select a gene? Applying the same thresholds to paired tubes selected only one of 64,128 gene-by-condition comparisons (**Fig. S3B**). Comparisons of exposed cells with mock selected 184 genes. Across conditions, 141 showed increases only, 42 showed decreases only, and one increased in some conditions and decreased in others (**Fig. S3C and D**). All 142 genes with an increase in at least one condition entered the subsequent models (**Table S1**).

By 30 min, *FOS*, *JUN*, *EGR1*, and *IER2* transcripts were more abundant than in mock cells (**Fig. 3C–E**). Immediate-early genes respond through regulatory proteins already present in the cell, permitting induction before synthesis of new host regulatory proteins (13, 14).

*FOS* RNA was detectable in approximately 16% of mock cells and 52% of cells exposed for 30 min. For *JUN*, these fractions were 31% and 64%. *FOS* was near its early maximum at 30 min, whereas *JUN* declined between 30 and 90 min. *JUNB* and *ATF3* also responded, while *ATF4* and *JUND* distributions largely overlapped (**Fig. 3D– F**). There was specificity to the induction. These transcription factor genes differed in both magnitude and timing.

### Early expression varies with inoculum exposure, cell-associated PV RNA, and time

Cells exposed to the same inoculum for the same length of time yielded different amounts of PV RNA. We wanted to distinguish an association with inoculum exposure from an association with cell-associated viral RNA or elapsed time. For each of the 142 selected genes, we fitted separate mixed-effects models to normalized log expression. Cells collected in the same sample share the same experimental conditions, so each model allowed the baseline expression to vary across samples via a random intercept. The estimated coefficients describe the direction and magnitude of the associations after accounting for this sample structure.

The exposure coefficient compares expression at 30 min with mock. A positive value indicates higher expression after inoculum exposure. The viral-RNA coefficient relates host expression to each cell’s normalized log expression of the PV genome, excluding mock cells. A positive value indicates higher host expression in cells yielding more PV RNA. The time coefficient describes the change from 30 to 90 min with GuHCl present, and a positive value indicates an increase over that interval. For display, time effects were expressed per hour, and viral-RNA coefficients were scaled by the difference in mean normalized log PV expression between exposed and mock cells. The three effects have different units, so their magnitudes are interpreted within each effect.

We tested coefficients against zero using *t* tests with Satterthwaite degrees of freedom to account for uncertainty in variance estimates. Benjamini–Hochberg adjustment across 142 genes for each effect controls the expected proportion of false discoveries among significant results (15). More genes were associated with exposure than with recovered PV RNA (**Fig. 4A and B**). All four immediate-early genes showed both associations; only *JUN* also had a significant time effect (adjusted *P* = 0.003, **Fig. S3E**).

**Figure 4.**
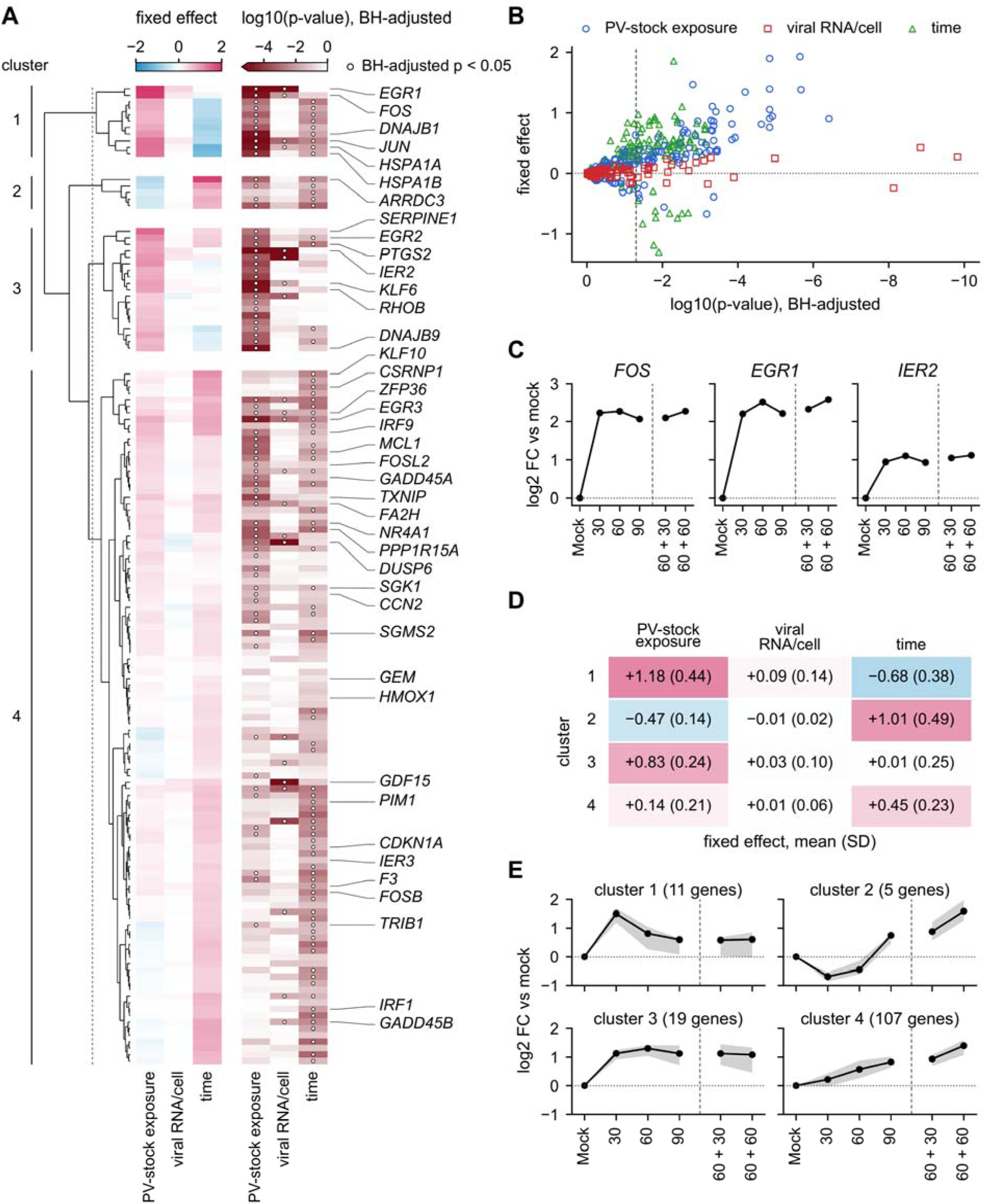
Host RNA responses have distinct associations with inoculum exposure, cell-associated PV RNA, and time. Mixed-effects models estimate these associations while allowing baseline expression to differ between replicate samples. The 142 genes selected in Fig. 3 were modeled using normalized log expression. Model fitting used lme4, afex, and lmerTest (45, 46, 47). **(A)** Fixed-effect estimates and log_₁₀_ Benjamini–Hochberg-adjusted P values for three effects. PV-stock exposure compares the 30-min exposed sample with mock. Viral RNA per cell describes the association between host expression and normalized log expression of the PV genome, with mock cells excluded from this model. Time describes the change over the GuHCl-maintained series. Positive exposure estimates indicate higher expression after exposure, positive viral-RNA estimates indicate higher expression in cells with more PV RNA, and positive time estimates indicate an increase with time. Time effects are shown per hour. Each viral-RNA coefficient is multiplied by the mean normalized log PV expression in exposed cells minus the corresponding mock mean. The three effects have different units, so their estimates should be compared within each effect. Rows and columns are ordered by complete-linkage clustering of the displayed fixed effects. White circles mark adjusted *P* < 0.05. Each coefficient was tested against zero using a t test with Satterthwaite degrees of freedom. Adjustment was performed across 142 genes separately for each effect. **(B)** Effect estimates plotted against their adjusted P values. Smaller adjusted P values give stronger evidence that the coefficient differs from zero. **(C)** Time courses of AUC-based log_2_ fold change for *FOS*, *EGR1*, and *IER2*. **(D)** Mean fixed-effect estimate and standard deviation across genes in each of four clusters, containing 11, 5, 19, and 107 genes. **(E)** Mean AUC-based log_2_ fold change and interquartile range across the genes in each cluster. The vertical dashed line separates the GuHCl-maintained collections from those after removal at 60 min.

Model-based clustering distinguished transient increases, sustained increases, gradual increases, and initial decreases followed by recovery (**Fig. 4C–E** and **Table S1**).

### Four patterns of gene expression after GuHCl removal

Which genes elevated after GuHCl removal had already responded during replication blockade? We compared mock, 60-min, 60+30, and 60+60 samples using per-sample AUCs. Of 18,902 protein-coding genes, 11,908 met the abundance criterion.

With two samples per condition, gene-specific variance estimates can be imprecise. Moderated t tests on log_2_(AUC per 1,000 cells + 1) borrow information across genes to stabilize these estimates (16). One Benjamini–Hochberg adjustment covered all six comparisons, with adjusted *P* values denoted *q*. At *q* < 0.05, 1,348 genes were elevated at both postrelease collections, including 128 of the initial 141 increased-only genes (**Fig. 5A and B** and **Table S2**).

**Figure 5.**
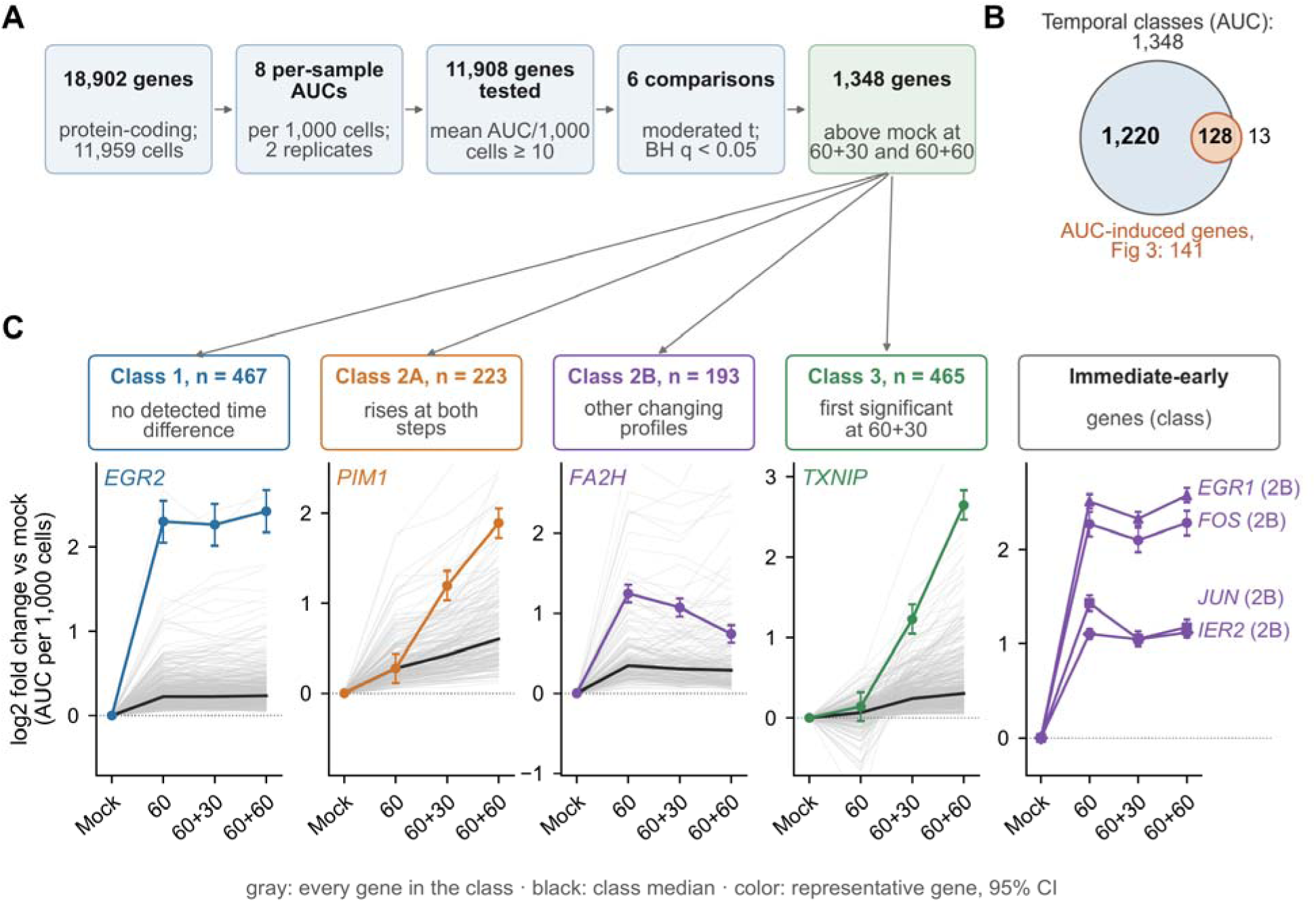
Host genes show four temporal patterns after GuHCl removal. **(A)** The four collections compared were mock, 60 min with GuHCl present, and 30 or 60 min after its removal at 60 min (60+30 and 60+60). The 11,959 cells comprised two samples per condition. AUC per 1,000 cells was calculated separately for each sample. Of 18,902 protein-coding genes, 11,908 had a mean AUC of at least 10 per 1,000 cells and entered six pairwise comparisons. Moderated t tests compare log_2_(AUC per 1,000 cells + 1) between collections, using information across genes to estimate the variance for each gene. A single Benjamini–Hochberg adjustment covered all six comparisons across 11,908 tested genes. Genes elevated relative to mock at both 60+30 and 60+60 with Benjamini–Hochberg-adjusted *P* < 0.05 were retained, yielding 1,348 genes. The moderated analysis was performed with limma (16), and adjusted P values are denoted q (15). **(B)** Area-proportional Venn diagram comparing these 1,348 genes with the 141 genes classified as induced in Fig. 3. Of these 141 genes, 128 were also elevated relative to mock at both collections after release. **(C)** Four temporal classes defined by the pairwise comparisons. Class 1 contains 467 genes elevated at 60 min with no detected difference among the three treated collections. Class 2A contains 223 genes that increase at each successive treated collection. The 193 class 2B genes were elevated at 60 min and differed among the three exposed collections without increasing at both successive steps. For the 465 class 3 genes, 60+30 was the first collection at which expression was significantly higher than in mock. Representative genes are *EGR2*, *PIM1*, *FA2H*, and *TXNIP*, respectively. Gray lines show individual genes, black lines show the class median, and colored lines show the representative gene with 95% confidence intervals calculated as the mean ± the moderated standard error times the 97.5th percentile of the t distribution used in the moderated analysis. The horizontal dashed line marks mock. The right-hand plot shows *FOS*, *JUN*, *EGR1*, and *IER2*, all assigned to class 2B. Per-sample values and class assignments are given in **Table S2**.

Pairwise comparisons distinguished four temporal classes (**Fig. 5C**). Class 1 contained 467 genes elevated at 60 min without subsequent significant changes. Class 2A contained 223 genes that increased successively, and class 2B contained 193 genes that changed after release, including all four immediate-early genes. Class 3 contained 465 genes first significantly elevated at 60+30. Thus, 883 of the 1,348 genes had already responded during replication blockade.

### Different subsets of induced genes are detectable in individual cells

We examined 123 genes associated with immediate-early responses, lipid metabolism, stress, infection, or cell death. The independent 6-h comparison retained three exposed and two mock samples, all hydantoin-treated. Counts, including PV, were randomly thinned to a common total UMI depth before AUC comparisons. Sixty-seven genes were elevated at 60 min, both postrelease collections, or 6 h (*q* < 0.05, **Table 1** and **Table S3**).

**Table 1.**
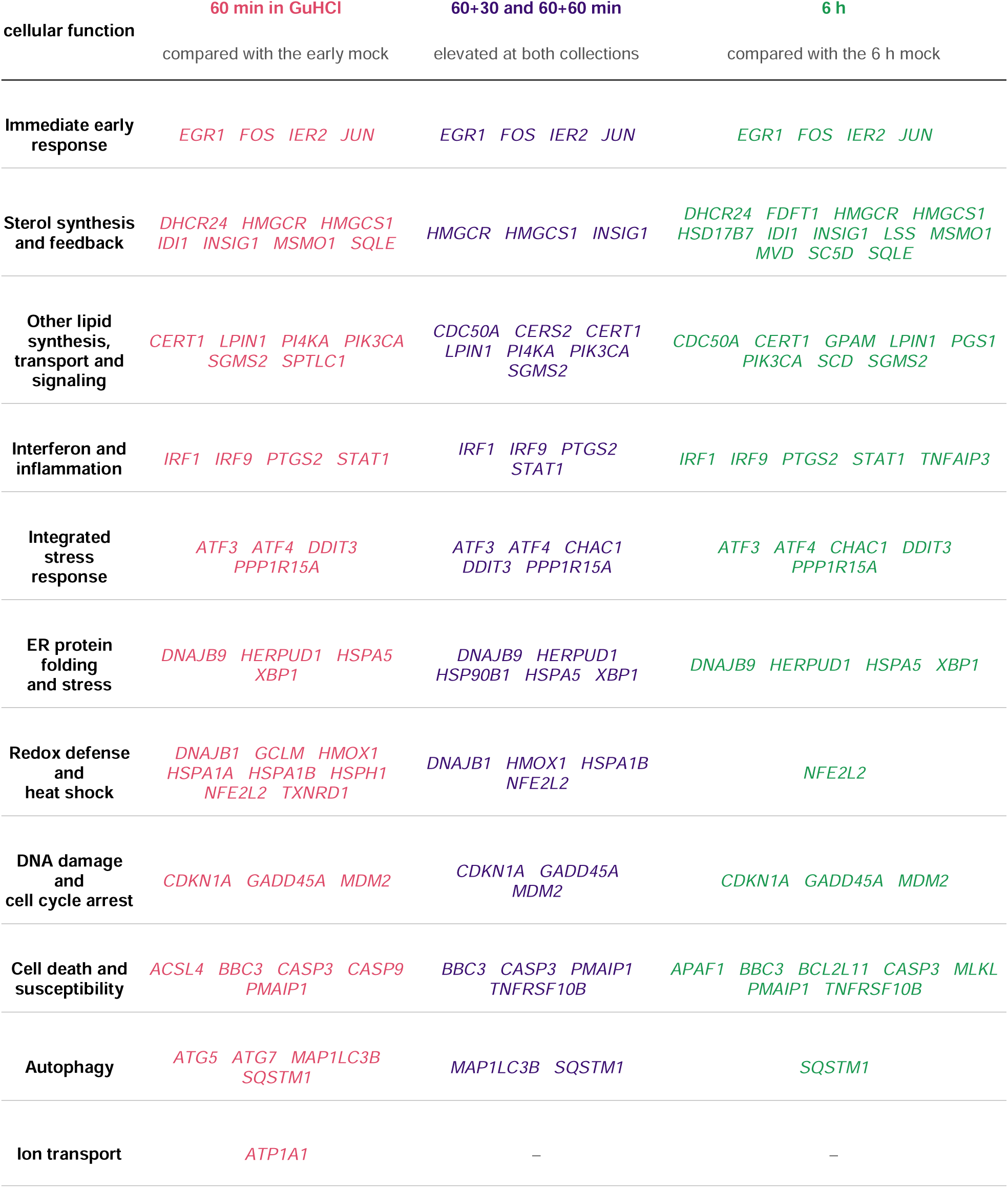
Induced host genes grouped by cellular function. Of the 123 genes examined in **Figs. 7–9, 67** had higher expression than the matched mock (adjusted *P* < 0.05) at 60 min, at both collections after GuHCl removal, or at 6 h. Gene symbols are grouped by the indicated functions. From smallest to largest, type sizes denote an increase of less than twofold, twofold to less than fourfold, or at least fourfold over the matched mock. Type sizes indicate fold change within each experiment. Expression was summarized as AUC per 1,000 cells relative to the matched mock, and testing used log_2_(AUC per 1,000 cells + 1). For the 6-h comparison, counts from all features, including PV, were randomly thinned to a common total UMI depth. Cells below the fifth-percentile target were excluded, and values were averaged across 20 draws. Early comparisons (**Table S2**) and six-hour comparisons used limma moderated t tests with Benjamini–Hochberg adjustment of P values. Full values and induction criteria are given in **Table S3**.

| **cellular function** | **60 min in GuHCl**<br>compared with the early mock | **60+30 and 60+60 min**<br>elevated at both collections | **6 h**<br>compared with the 6 h mock |
|---|---|---|---|
| **Immediate early response** | *EGR1 FOS IER2 JUN* | *EGR1 FOS IER2 JUN* | *EGR1 FOS IER2 JUN* |
| **Sterol synthesis and feedback** | *DHCR24 HMGCR HMGCS1 IDI1 INSIG1 MSMO1 SQLE* | *HMGCR HMGCS1 INSIG1* | *DHCR24 FDFT1 HMGCR HMGCS1 HSD17B7 IDI1 INSIG1 LSS MSMO1 MVD SC5D SQLE* |
| **Other lipid synthesis, transport and signaling** | *CERT1 LPIN1 PI4KA PIK3CA SGMS2 SPTLC1* | *CDC50A CERS2 CERT1 LPIN1 PI4KA PIK3CA SGMS2* | *CDC50A CERT1 GPAM LPIN1 PGS1 PIK3CA SCD SGMS2* |
| **Interferon and inflammation** | *IRF1 IRF9 PTGS2 STAT1* | *IRF1 IRF9 PTGS2 STAT1* | *IRF1 IRF9 PTGS2 STAT1 TNFAIP3* |
| **Integrated stress response** | *ATF3 ATF4 DDIT3 PPP1R15A* | *ATF3 ATF4 CHAC1 DDIT3 PPP1R15A* | *ATF3 ATF4 CHAC1 DDIT3 PPP1R15A* |
| **ER protein folding and stress** | *DNAJB9 HERPUD1 HSPA5 XBP1* | *DNAJB9 HERPUD1 HSP90B1 HSPA5 XBP1* | *DNAJB9 HERPUD1 HSPA5 XBP1* |
| **Redox defense and heat shock** | *DNAJB1 GCLM HMOX1 HSPA1A HSPA1B HSPH1 NFE2L2 TXNRD1* | *DNAJB1 HMOX1 HSPA1B NFE2L2* | *NFE2L2* |
| **DNA damage and cell cycle arrest** | *CDKN1A GADD45A MDM2* | *CDKN1A GADD45A MDM2* | *CDKN1A GADD45A MDM2* |
| **Cell death and susceptibility** | *ACSL4 BBC3 CASP3 CASP9 PMAIP1* | *BBC3 CASP3 PMAIP1 TNFRSF10B* | *APAF1 BBC3 BCL2L11 CASP3 MLKL PMAIP1 TNFRSF10B* |
| **Autophagy** | *ATG5 ATG7 MAP1LC3B SQSTM1* | *MAP1LC3B SQSTM1* | *SQSTM1* |
| **Ion transport** | *ATP1A1* | – | – |

No cell yielded detectable RNA from all 67 genes (**Fig. 6A**). A within-cell expression score summed each gene’s host-UMI-normalized abundance relative to its matched mock mean, then scaled by the sum of gene-specific observed maxima. Higher scores reflect more detected genes, greater relative abundance, or both. Median scores exceeded matched mock at 60 min, after GuHCl removal, and 6 h (**Fig. 6B**).

**Figure 6.**
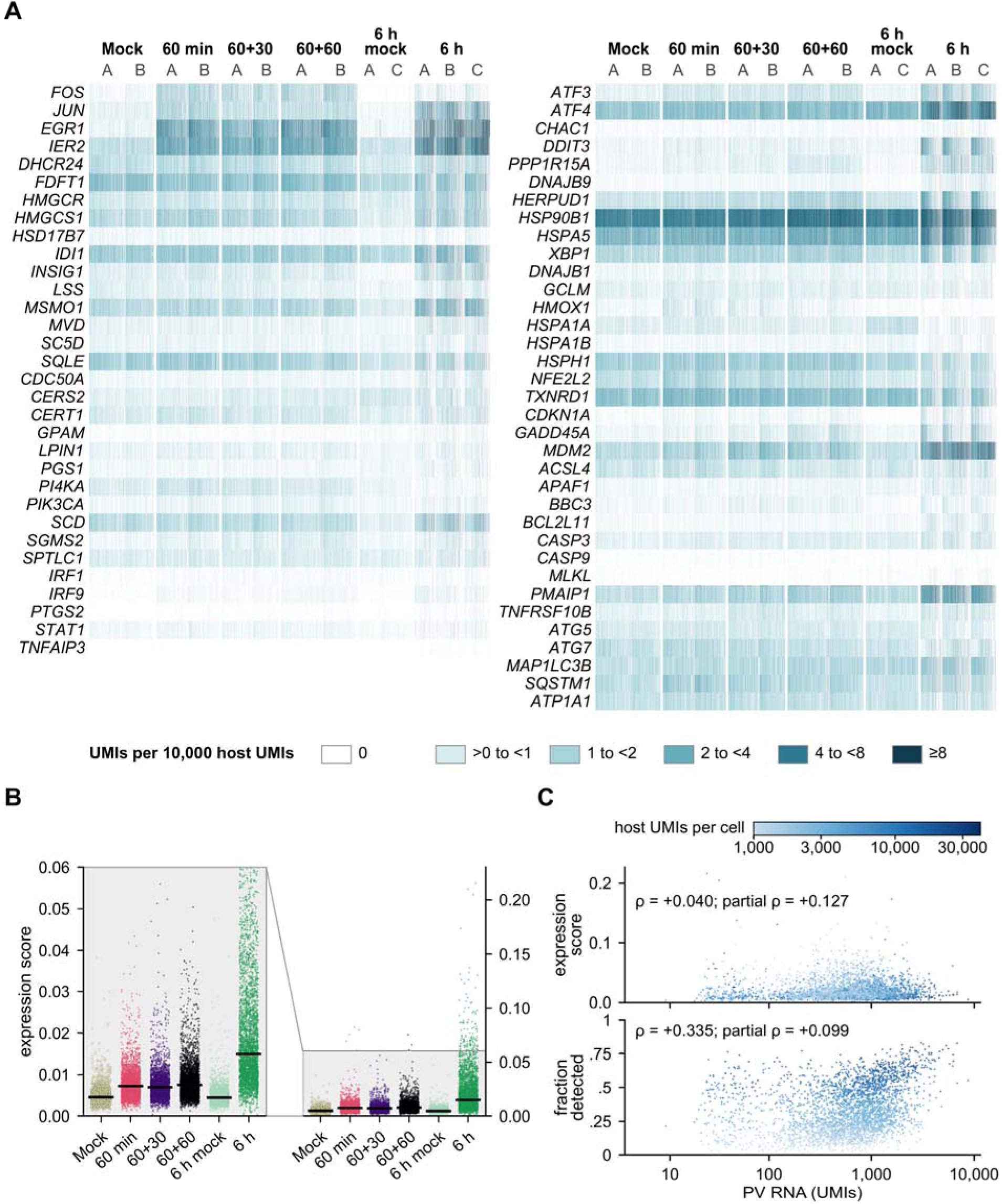
Different subsets of the 67-gene panel are detected in individual cells. The 67 genes were selected from the set of 123 genes because their expression was elevated relative to matched mock (adjusted *P* < 0.05) at 60 min, at both collections after GuHCl removal, or at 6 h (Table 1 and **Table S3**). The early experiment comprised two samples per condition. The separate 6-h experiment comprised three exposed samples and two retained mock samples. **(A)** Each row represents a gene and each column represents a cell. Within each sample, cells are ordered by the number of panel genes detected. Colors indicate UMIs from that gene per 10,000 host UMIs. Sample identities are shown above each block, and cell counts are provided in **Fig. S4**. **(B)** Per-cell expression scores summarize expression across the 67 genes. For each cell, a gene’s UMIs per 10,000 host UMIs were expressed relative to that gene’s mean across pooled cells in the matched mock. Every mock mean was nonzero, and scoring used the original counts. These relative values were summed and divided by the sum of the gene-specific maxima across all cells. Higher scores indicate greater combined expression of the panel relative to mock. Black bars mark medians. The left plot enlarges the lower portion of the distribution, and the right plot shows its full range. **(C)** Expression score (top) and fraction of the 67 genes detected (bottom) plotted against captured PV RNA in the 3,408 exposed cells collected at 6 h. Each point is one cell. Color gives the total host UMIs recovered per cell. Vertical jitter separates overlapping values in the fraction-detected plot. Spearman’s ρ describes whether cells with higher values of the host measure also rank higher in captured PV RNA. For partial ρ, the host measure and PV RNA were each ranked and regressed on the rank of total host UMIs, and the two sets of residuals were correlated. The covariate includes only host UMIs. For the expression score, ρ was 0.040 before and 0.127 after adjustment. For the fraction of panel genes detected, the corresponding values were 0.335 and 0.099. Samples were pooled within each collection.

Did cells with a higher expression score also yield more PV RNA? We ranked the 3,408 exposed cells collected at 6 h by each measurement and compared the ranks using Spearman’s correlation coefficient, ρ. A value approaching 1 indicates that the two measurements place cells in much the same order, a value approaching −1 indicates the reverse order, and a value near zero indicates little correspondence between the rankings. Using ranks allows us to assess a monotonic association without requiring a linear relationship between the measured abundances. The correlation between the expression score and recovered PV RNA was ρ = 0.040.

RNA recovery affects detection of low-abundance transcripts. We therefore regressed ranked host measurements and ranked PV UMIs on ranked total host UMIs, excluding PV from this covariate, and correlated the residuals. This partial ρ describes association after adjusting for host RNA recovery. Adjustment increased the score correlation from 0.040 to 0.127 and reduced the detected-gene fraction correlation from 0.335 to 0.099 (**Fig. 6C**).

Adjusted correlations were also weak at early collections (**Fig. S4A–B**). Host UMIs reflect cellular RNA abundance and assay recovery, so adjustment can remove variation from either source. An independent recovery measure would be needed to distinguish capture efficiency from biological changes in host RNA. Across collections, individual cells yielded different subsets of the induced-gene panel, while both the panel expression score and the fraction of genes detected showed little association with recovered PV RNA after adjustment for total host UMIs.

### The immediate-early response is detectable at 6 h

At 6 h, *JUN*, *EGR1*, and *IER2* distributions shifted above mock when normalized to all captured transcripts, whereas *FOS* largely overlapped mock (**Fig. 7A**). Exposed cells yielded about one-quarter as many host RNA molecules per cell. After total-count depth matching, AUC comparisons identified increases in all four genes (**Table 1** and **Table S3**). This analysis differs from the host-only normalization and adjustment in **Fig. 6**.

**Figure 7.**
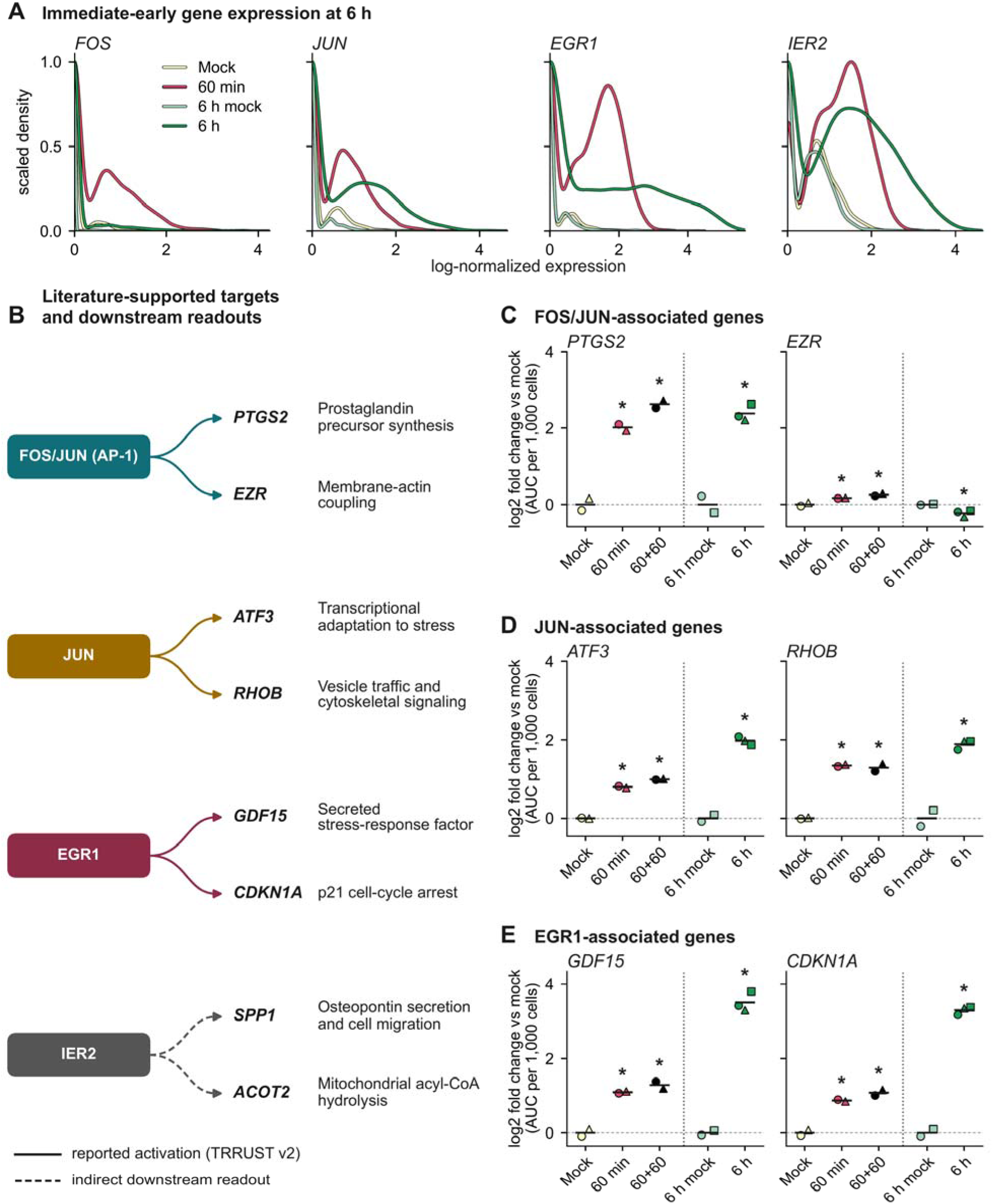
Immediate-early transcripts and several associated host transcripts are also elevated in the independent 6-h experiment. **(A)** Per-cell expression distributions for *FOS*, *JUN*, *EGR1*, and *IER2* in mock and 60-min samples from the early experiment and in matched mock and exposed samples from the separate 6-h experiment. Expression was normalized to 10,000 UMIs per cell using total counts across all features, including PV, log-transformed, and pooled across samples within each condition. Each density curve was scaled to a maximum of 1. **(B)** Literature-supported relationships connecting the protein products of the immediate-early genes with the indicated genes or downstream readouts. Solid arrows mark reported transcriptional activation cataloged in TRRUST v2 (17). Dashed arrows identify indirect downstream relationships. The indirect IER2-linked readouts derive from published studies in other cell systems (18, 48). **(C–E)** Log_2_ fold changes in AUC per 1,000 cells relative to the mean of the experiment’s own mock samples, for selected genes associated with c-Fos/c-Jun **(C)**, c-Jun **(D)**, and EGR1 **(E)**. Symbols represent individual samples, and horizontal bars mark the means. The early collections have two samples per condition. The 6-h experiment has three exposed samples and two mock samples after exclusion of one mock sample with 81 recovered cells. Limma moderated t tests compared log_2_(AUC per 1,000 cells + 1), with one Benjamini–Hochberg adjustment per comparison over the genes shown. For the 6-h comparison, counts were thinned to a common depth before the AUC was calculated. An asterisk marks adjusted *P* < 0.05. Both exposed and mock cells in the 6-h experiment received hydantoin to block virion assembly. The early and 6-h experiments used different stocks and treatments. Each exposed group was compared with the mock from the same experiment.

Genes associated with immediate-early regulators also responded (**Fig. 7B**) (17). *PTGS2*, *ATF3*, and *RHOB* were elevated in both experiments. *EZR* increased early and was below mock at 6 h. *GDF15* and *CDKN1A* increases were larger at 6 h (**Fig. 7C–E**). These sample-level AUC comparisons used moderated t tests.

### Transcripts encoding cholesterol-synthesis enzymes are elevated at 6 h

Immediate-early proteins have known roles in lipid metabolism (**Fig. 8A**) (18–23). Did transcripts encoding enzymes at multiple steps in a biosynthetic pathway increase?

**Figure 8.**
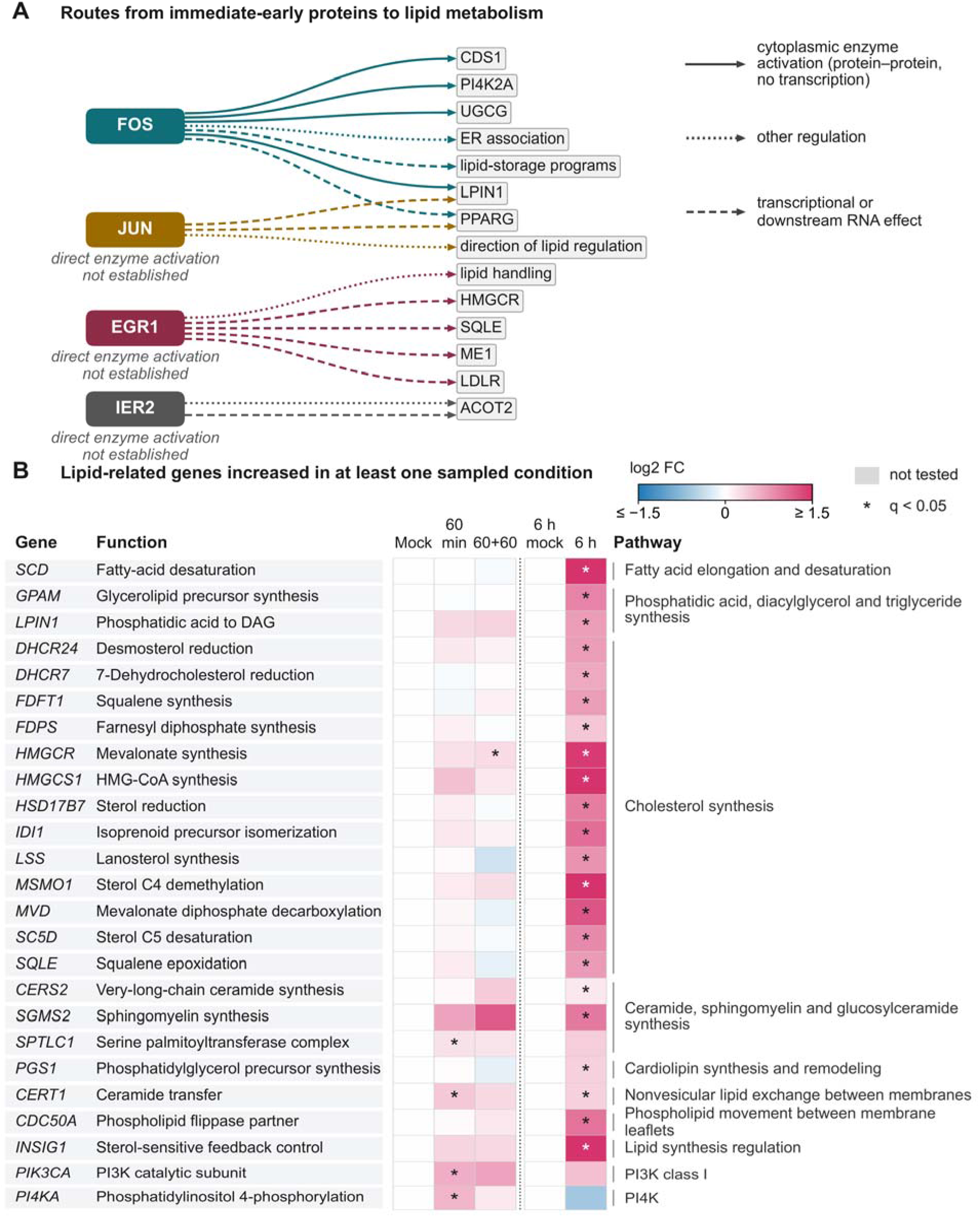
Immediate-early proteins are linked to lipid regulation, and lipid-related transcripts increase after PV exposure. **(A)** Literature-supported routes linking the products of *FOS*, *JUN*, *EGR1*, and *IER2* to lipid metabolism. Solid arrows identify cytoplasmic enzyme activation through protein–protein interactions. Dotted arrows include association of c-Fos with the endoplasmic reticulum and the other regulatory relationships labeled in the diagram. Dashed arrows indicate transcriptional regulation or a downstream change in RNA. Sources describe c-Fos interactions with lipid-synthesis enzymes (19, 20, 21), c-Jun regulation of *LPIN1* (22), EGR1 regulation of cholesterol-synthesis genes (23), and an indirect IER2–*ACOT2* relationship in a mouse liver model (18). **(B)** Log_2_ fold changes relative to matched mock for 25 genes from the predefined lipid metabolism-related set that increased with adjusted *P* < 0.05 in at least one of the three displayed exposed collections. Rows give gene symbols, functions, and pathways. Red indicates increased expression, blue decreased expression, and gray a comparison that was not tested. A value of zero corresponds to the matched mock mean. Asterisks mark Benjamini–Hochberg-adjusted *P* < 0.05. Fold changes were calculated from host-normalized sample-level pseudobulk counts with a pseudocount of 0.5. Two-sided Welch tests compared log_2_(host-normalized pseudobulk + 0.5), with a single Benjamini–Hochberg adjustment across 3,069 finite tests covering the 557 catalog genes and six contrasts. The early experiment has two samples per collection. The separate 6-h experiment has three exposed samples and two retained mock samples. Each exposed group is compared with its matched mock. Panel A summarizes published relationships. Panel B reports the transcript measurements from this study.

We summed host counts across cells within each sample (pseudobulk) and normalized using median-of-ratios size factors. Two-sided Welch tests compared log_2_(host-normalized pseudobulk + 0.5), allowing unequal variances. One Benjamini–Hochberg adjustment covered 3,069 finite tests across the catalog genes and six contrasts in **Figs. 8B and 9**. Twenty-five lipid metabolism-related genes increased in at least one collection. At 6 h, all 13 cholesterol-biosynthesis genes examined were elevated, including *HMGCS1* and *HMGCR* near the pathway’s beginning and *DHCR7* and *DHCR24* at late reduction steps (**Fig. 8B**).

**Figure 9.**
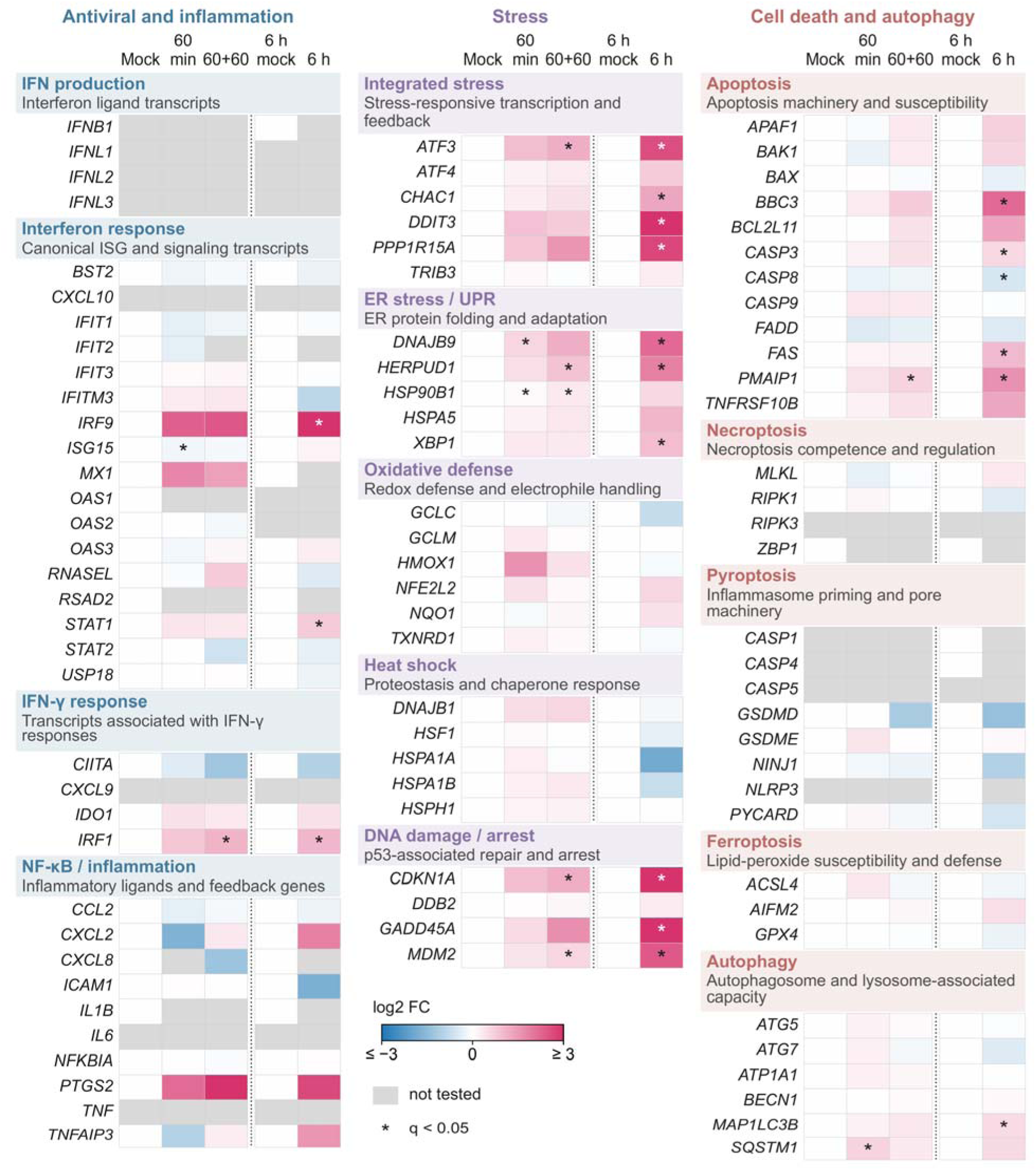
Stress- and cell-death-associated transcripts increase with little coordinated induction of interferon-stimulated genes. Heat maps show 94 predefined genes grouped as antiviral or inflammation-associated (35 genes), stress-associated (26 genes), and associated with cell-death susceptibility or autophagy (33 genes). Values are log_2_ fold changes from host-normalized sample-level pseudobulk counts relative to the matched mock for the early and separate 6-h experiments, with a pseudocount of 0.5. Two-sided Welch tests compared log_2_(host-normalized pseudobulk+ 0.5). The Benjamini–Hochberg adjustment covered 3,069 finite tests across 557 catalog genes and six contrasts. Red indicates increased expression and blue decreased expression. Zero corresponds to the matched mock mean. Gray indicates a comparison that was not tested. Asterisks mark Benjamini–Hochberg-adjusted *P* < 0.05 in either direction. The early collections have two samples each. The separate 6-h experiment has three exposed samples and two retained mock samples. Genes are arranged by the cellular functions given in the subheadings.

### Stress-associated transcripts increase with little coordinated interferon-stimulated gene induction

Could immediate-early induction form part of a broader antiviral response? Among 94 genes associated with antiviral responses, stress, cell death, or autophagy, we observed little coordinated induction of interferon-stimulated genes (**Fig. 9**). Stress- and cell-death-associated transcripts became more prominent at 6 h.

### The poliovirus receptor (PVR) is dispensable for *FOS* and *EGR1* induction

Receptor attachment was early enough to account for induction. We measured *FOS* and *EGR1* by RT-qPCR in wild-type (WT) and *PVR* knockout (KO) cells with GuHCl present. Induction was mock *Ct* minus sample *Ct* for equal RNA-input volumes. Positive values indicate earlier detection than mock. Both genes increased in both genotypes in three independent experiments (**Fig. 10A and B**).

**Figure 10.**
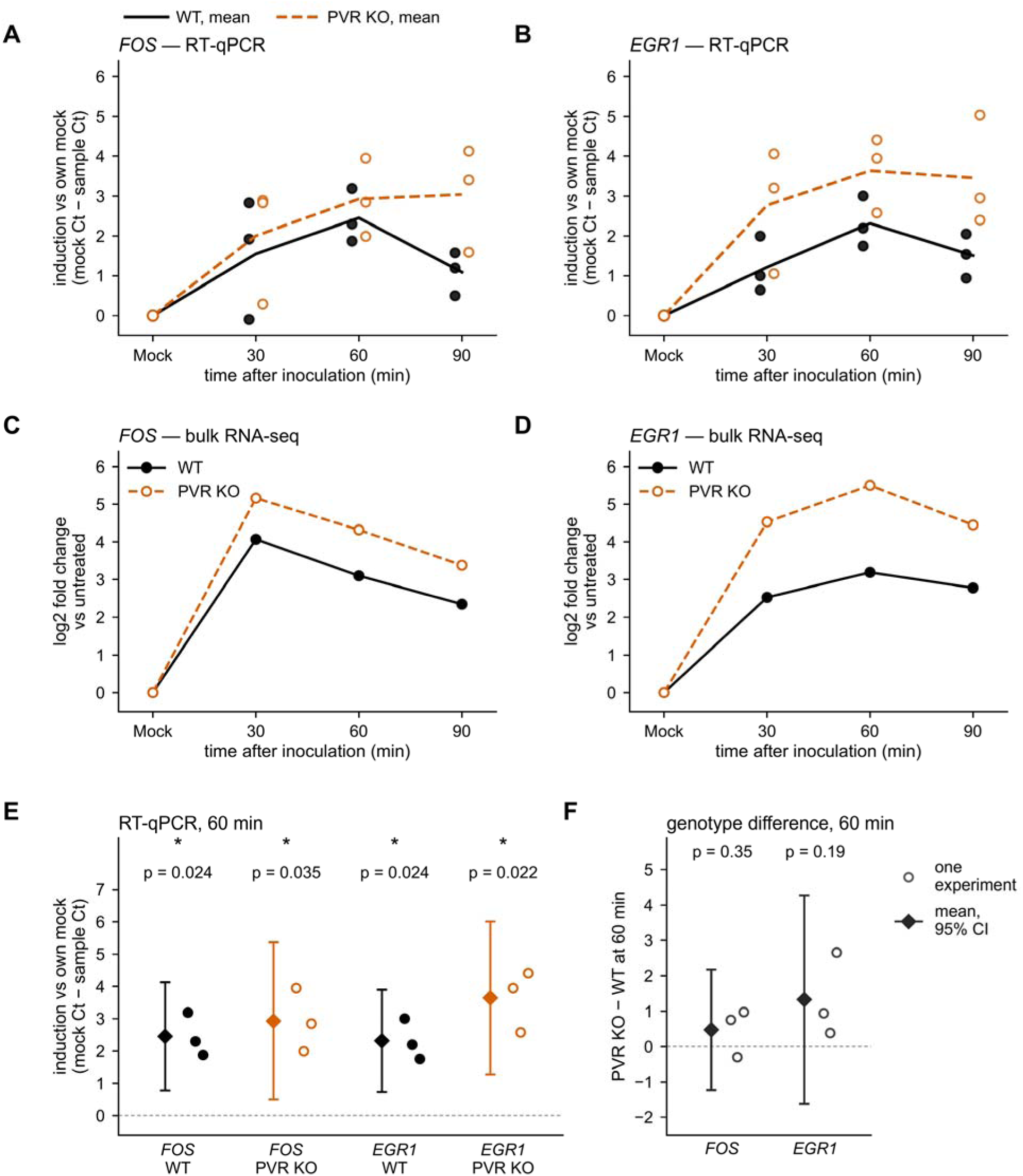
The PV inoculum induces *FOS* and *EGR1* RNA in cells lacking PVR. (A, **B)** RT-qPCR measurements of *FOS* (A) and *EGR1* (B) after PV-WT exposure in WT and *PVR* KO HAP1 cells. GuHCl was present in every sample, including the mock controls. Technical duplicates were averaged within each sample. For each gene and genotype, induction was calculated by subtracting the sample Ct from the mean mock Ct pooled across time points within the same experiment. A positive difference indicates a higher target RNA signal in an equal volume of sample RNA. Zero indicates the same Ct as the mock reference. Each point represents one of three independent biological experiments. Lines show the means. **(C, D)** Corresponding *FOS* and *EGR1* responses in the bulk RNA-seq libraries from preparation 2 in Fig. 11. Values are log_2_ fold changes relative to the untreated libraries of the same genotype, following the correction described in Materials and Methods. These bulk comparisons are descriptive. **(E)** RT-qPCR induction at 60 min, with individual biological experiments, means, and 95% confidence intervals. Two-sided one-sample t tests ask whether mean induction differs from zero for each gene and genotype. Asterisks indicate unadjusted *P* < 0.05. **(F)** Differences between *PVR* KO and WT induction at 60 min, paired within each of the three experiments. Positive values indicate greater induction in KO cells. The paired t test asks whether the average KO–WT difference across the three experiments departs from zero. Means and 95% confidence intervals are shown. No significant genotype difference was detected.

Bulk RNA-seq also detected increases in both genotypes. These time courses had one treated lysate per collection and were descriptive (**Fig. 10C and D**).

One-sample t tests asked whether mean 60-min induction differed from zero, the mock reference. Both genes were induced in both genotypes (unadjusted *P* = 0.022– 0.035, **Fig. 10E**), establishing that PVR was dispensable.

Paired t tests compared the three within-experiment KO minus WT differences. Their 95% confidence intervals included zero, with no significant genotype difference detected (*P* = 0.35 for *FOS* and 0.19 for *EGR1*, **Fig. 10F**).

### Material from uninfected cells elicits an immediate-early response

Were cells responding to material accompanying virus? We compared HeLa PV stocks with or without serum, mock HeLa stock, and eight HAP1 producer-cell supernatants across 18 preparation–recipient combinations at 90 min (**Fig. 11A** and **Table S4**).

**Figure 11.**
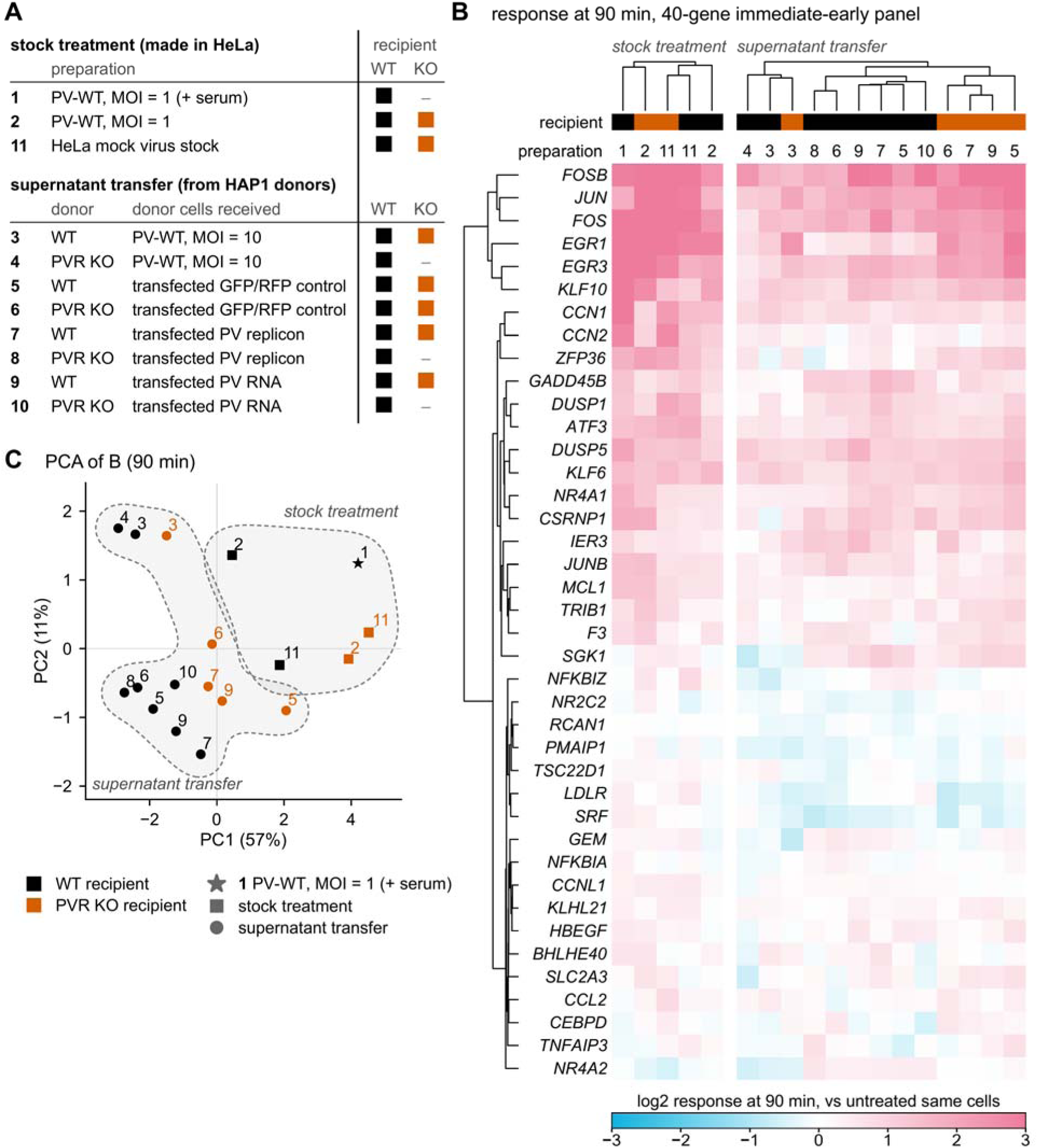
Cell-derived preparations induce immediate-early RNA responses in both recipient genotypes. **(A)** Three direct HeLa-derived preparations and eight HAP1 producer-cell supernatants were applied to WT or *PVR* KO recipient cells, yielding 18 preparation–recipient combinations. The diagram identifies the producer material and recipient genotype. Collections were made at 0, 30, and 90 min for all combinations and at 60 min for 10 of 18 combinations. Ninety minutes is the latest collection shared by all 18 combinations. Zero-minute values are included in **Fig. S7**. **(B)** Responses of 40 genes from the external 46-symbol NHLBI Mammalian Immediate Early Genes list. These 40 were present in the corrected expression matrix and had mean untreated raw counts per million of at least 1 in both genotypes. For each gene, we subtracted its mean corrected log_2_(CPM + 1) in two untreated libraries from its value in treated cells of the same genotype. A positive difference indicates higher relative abundance in the treated sample. Repeat sequencing measurements from the same lysate were averaged. The gene list was compiled from the NHLBI resource and its cited study (14, 24). **(C)** Principal component analysis of the responses in panel B. The percentage on each axis gives the fraction of variation represented by that component. Each point represents a preparation–recipient combination. RUVs correction with one technical factor was estimated using repeat sequencing of the same lysates (**Fig. S6B and C**). Each combination at 90 min is represented by one treated lysate. The comparisons are descriptive, and no differential-expression tests were applied.

Of 46 independently cataloged immediate-early genes (14, 24), 40 met expression criteria. The three HeLa preparations, including uninfected-cell mock stock, elicited similar profiles, with *FOSB*, *JUN*, *FOS*, *EGR1*, and *EGR3* elevated (**Fig. 11B**).

Principal component analysis constructs axes summarizing the largest sources of variation among profiles. The first component explained 57% of the variation and largely separated HeLa preparations from HAP1 supernatants (Fig. 11C). Producer cell line and collection method differed between these groups.

PV RNA was detectable in several producer supernatants but below detection in the WT control-RNA preparation (**Fig. S5A–B**). Lower lactate dehydrogenase (LDH) signals in supernatants than stock lysates indicated less producer-cell lysis (**Fig. S5C**). Mock-stock recipient libraries contained fewer than 100 PV reads per million (**Fig. S5D**).

Repeated sequencing of shared lysates allowed direct estimation of technical variation. RUVs removed one technical factor (25). Correction reduced run-associated variation and improved agreement between repeat measurements, evaluated with each lysate withheld from fitting (**Fig. S6A–C**). Responses were corrected log_2_(counts per million + 1) differences from two untreated references per genotype. Each preparation–recipient combination had one treated lysate, so comparisons were descriptive.

Median responses across the 40 genes were positive for all 18 combinations and remained positive after excluding *FOS*, *JUN*, and *EGR1* (**Fig. S6D–E**).

Several 0-min *FOS* measurements already exceeded untreated references, whereas *EGR1* generally rose later (**Fig. S7A–F**), so untreated cells supplied the preexposure reference. In WT recipients at 30 and 60 min, *FOS* responses were larger after stock exposure than after supernatant from PV-exposed producers (**Fig. S7C**). Uninfected-cell material was sufficient for induction.

### *FOS* knockout reduces viral reporter accumulation and infectious yield

*FOS* encodes a protein with established roles in lipid biosynthesis. To examine its contribution to infection, we transfected WT and *FOS* KO cells with subgenomic replicon RNA, bypassing attachment and entry. Luciferase activity increased in both genotypes but was lower in KO cells. KO activity exceeded the GuHCl-treated input-translation control (**Fig. 12A**).

**Figure 12.**
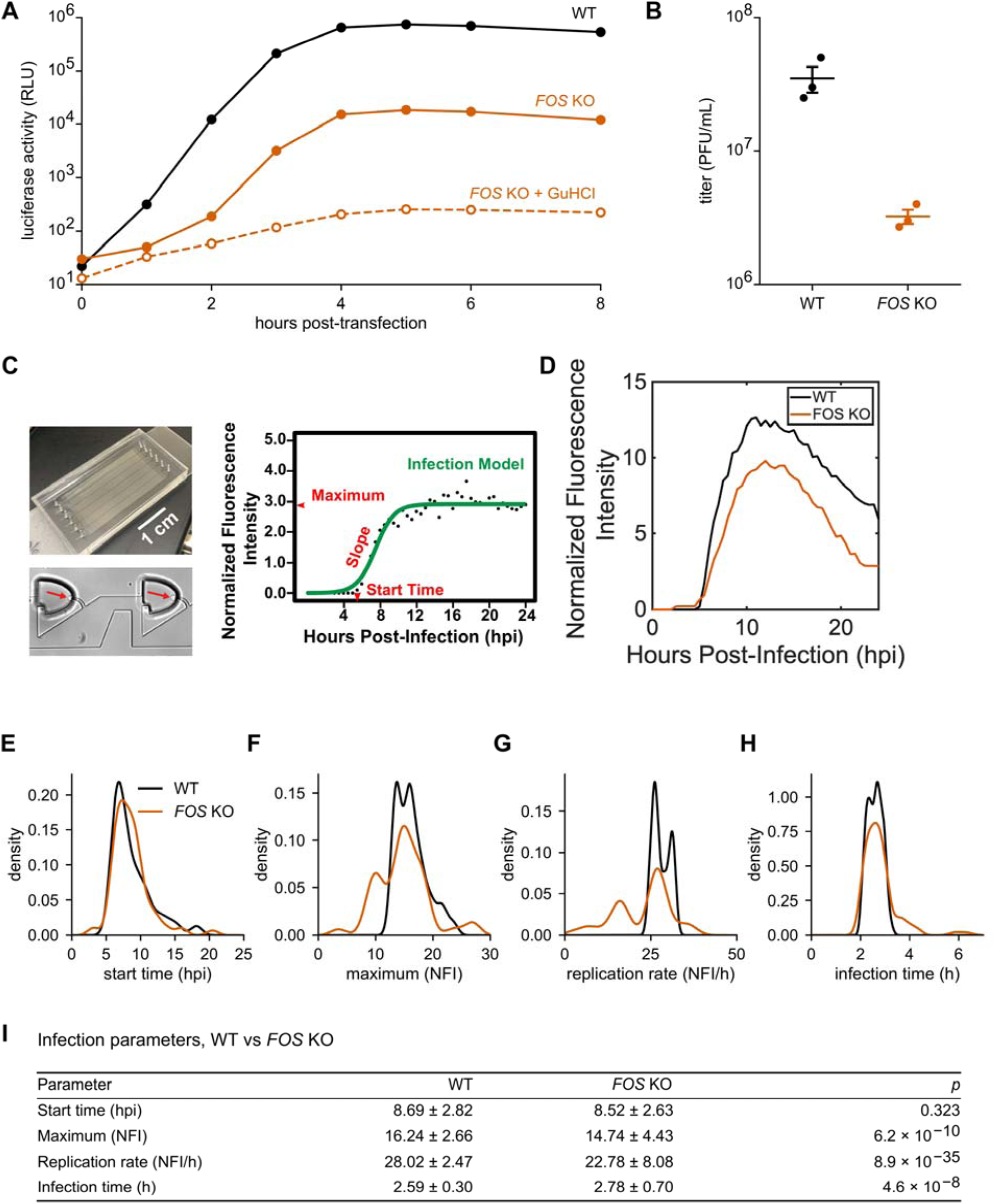
Reporter expression and infectious yield in wild-type cells and cells lacking *FOS*. **(A)** Firefly luciferase activity after delivery of a subgenomic PV replicon to WT or *FOS* KO HAP1 cells. KO cells were also examined with 3 mM GuHCl. In the GuHCl-treated control, reporter activity reflects translation of input RNA while genome replication is blocked. Activity is reported as relative light units over 8 h, without normalization. The panel shows one representative experiment of three independent experiments. **(B)** Infectious virus yield at 6 h after adsorption of PV-WT, measured by plaque assay. Each genotype has three independent biological replicates. Points represent individual replicates, and bars show mean ± standard error. **(C)** Single cell virology tools and data analysis. Cells are isolated in a PDMS chip and imaged individually over time. Averaged single-cell trajectories reproduce bulk infection dynamics. **(D)** Mean normalized reporter-fluorescence trajectories. Normalized fluorescence intensity (NFI) is the cell signal above the well background divided by that background. **(E–H)** Distributions of time to first detectable reporter fluorescence (**E**, h), peak fluorescence (**F**, NFI), slope at half-maximum fluorescence (**G**, NFI/h), and time from first detection to peak fluorescence (**H**, h). The labels “replication rate” and “infection time” refer to the fluorescence slope at half-maximum (NFI/h) and the interval from reporter onset to peak (h), respectively. The density curves show the distribution of each parameter across cells of each genotype. **(I)** Means ± standard deviations for the quantities in panels E–H. Two-sided Welch’s unpaired t tests compare genotype means while allowing their variances to differ. Each test uses one observation per cell. The four P values are unadjusted for multiple testing. The displayed experiment contains 529 WT cells and 451 KO cells and is one of two independent experiments. Mean time to first detectable fluorescence was 8.69 h in WT cells and 8.52 h in knockout cells (*P* = 0.323). Knockout cells had a lower mean slope at half-maximum, a longer mean interval from onset to peak, and a lower mean peak fluorescence.

At 6 h after adsorption, infectious yield was approximately tenfold lower in KO cells (three biological replicates per genotype, **Fig. 12B**).

Single-cell reporter-virus measurements described onset, peak, slope at half-maximum, and onset-to-peak interval (**Fig. 12C and D**). These report when fluorescence becomes detectable, how high and rapidly it rises, and how long the rise takes. The displayed experiment, one of two performed independently, included 529 WT and 451 KO cells. Welch’s unpaired *t* tests allowed unequal variances; four *P* values were unadjusted. Mean onset was similar, 8.69 h in WT and 8.52 h in KO (*P* = 0.323, **Fig. 12E**).

KO cells had lower mean peak fluorescence (14.74 versus 16.24 NFI), lower slope (22.78 versus 28.02 NFI/h), and longer onset-to-peak intervals (2.78 versus 2.59 h), each with P ≤ 4.6 × 10−8 (**Fig. 12F–I**). NFI denotes normalized fluorescence intensity, the cell signal above well background divided by that background. The genotype differences therefore appeared after reporter onset.

### PV-induced membrane clusters differ in *FOS* knockout cells

Given c-Fos’s roles in lipid biosynthesis, we compared infected-cell ultrastructure by transmission electron microscopy with uninfected cells as a reference (**Fig. 13A–C**). At 6 h with hydantoin, both genotypes contained tubulovesicular clusters; fewer were visible in the KO fields examined. WT profiles contained electron-dense lumen material, whereas several KO profiles had more electron-lucent lumens (**Fig. 13**).

**Figure 13.**
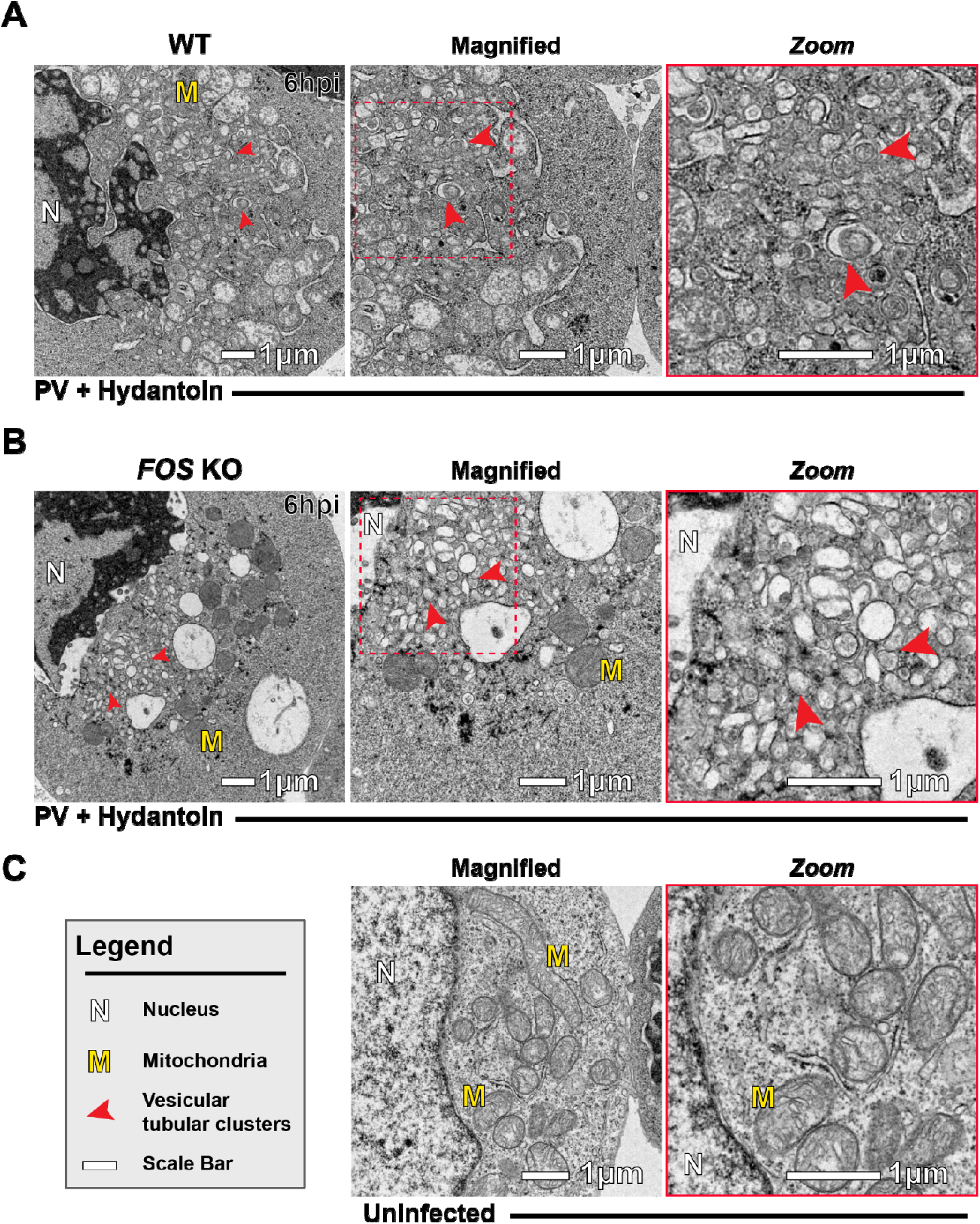
*FOS* loss is associated with altered PV-induced membrane profiles. Representative transmission electron micrographs of WT HAP1 **(A)** and *FOS* KO HAP1 **(B)** collected 6 h after PV exposure, with 50 µg/mL hydantoin present to block virion assembly. Uninfected HAP1 cells are shown in **(C)**. The rightmost images enlarge the boxed regions in the central images. The illustrated wild-type membrane profiles contain electron-dense material. Several knockout profiles have more electron-lucent lumens. Scale bar, 1 µm. At least five cells were fully imaged per genotype, with one grid per genotype per experiment. The images were compared qualitatively. Data are representative of a single independent experiment.13

### Few enterovirus RNA-seq studies document inoculum preparation

We examined 41 enterovirus RNA-seq reports for the producer system and harvested material (**Table S5**). One study used clinical specimens, and eight had unclassifiable methods. Seven of 32 assessable studies (22%) documented both details directly or through a cited method. None documented matched uninfected producer-cell material as the RNA-profiling control.

## Discussion

Why do genetically identical cells exposed to poliovirus (PV) differ so substantially in the course and outcome of infection? We would like to identify the RNAs, proteins, and lipids that account for these differences. Doing so requires following a cell long enough to define its infection kinetics before collecting it for molecular analysis. Could genes responding near the beginning of infection still be recognized hours later? We used guanidine hydrochloride (GuHCl) to permit translation of the incoming PV genome while blocking its replication and profiled individual cells. Host RNA changed by the earliest 30-min collection. Four immediate-early genes, *FOS*, *JUN*, *EGR1*, and *IER2*, stood out in both the GuHCl-blocked early profiles and an independent 6-h experiment (**Fig. 7A**, **Table 1**, and **Table S3**). An early gene-expression signature therefore remains identifiable after 6 h of infection.

The immediate-early response (IER) provides a mechanism by which an extracellular signal can rapidly change the activities available to a cell. Its initiation uses signaling and regulatory proteins already present, allowing transcription to begin before new host regulatory proteins have been made (13, 14). The products of the induced genes can then extend the response. For example, c-Fos and c-Jun form activator protein 1 (AP-1), which regulates transcription of additional genes (26). Such responses occur during infections with diverse viruses. Increases in *FOS* and *JUN* RNA have been reported hours after PV or coxsackievirus B3 (CVB3) exposure (27), and direct measurements after human cytomegalovirus exposure showed transcription of both genes peaking at about 40 min (28).

Does this early regulatory response matter for PV multiplication? *FOS* provided a direct functional connection. At 6 h after adsorption, *FOS* knockout cultures yielded approximately one-tenth as much infectious PV as wild-type (WT) cultures (**Fig. 12B**). Knockout cells also showed lower luciferase activity after direct delivery of subgenomic replicon RNA, which bypassed particle attachment and entry (**Fig. 12A**). The test detected no significant difference in reporter onset between genotypes. The subsequent rise was slower in knockout cells, the interval from onset to peak was longer, and the peak was lower (**Fig. 12C–I**). EGR1 promotes EV-A71 replication through direct binding to viral genomic RNA (29). Together, these findings identify two immediate-early regulators that enteroviruses can use to support multiplication.

The known activities of c-Fos suggest how this early response could affect PV multiplication. In addition to regulating transcription, c-Fos can associate with membranes and interact directly with enzymes involved in lipid synthesis. Published studies describe its activation of enzymes involved in phosphoinositide, glycolipid, and phospholipid production, including CDS1, PI4K2A, UGCG, and lipin 1 (19, 20, 21). The viral 3CD protein alone can induce synthesis of phosphatidylinositol 4-phosphate (PI4P) and phosphatidylcholine and promote membrane biogenesis (30). An early host response that increases lipid-producing capacity could cooperate with these viral activities before genome amplification.

We observed a membrane phenotype in *FOS* knockout cells as well as the defects in reporter accumulation and infectious yield. With virion assembly blocked by hydantoin, both genotypes formed tubulovesicular membrane clusters. Fewer clusters were visible in the knockout fields examined, and several knockout profiles had more electron-lucent lumens (**Fig. 13**). We propose that c-Fos influences the composition or organization that enables these structures to function during virus multiplication. Its effects on lipid synthesis provide a biochemical basis for this proposal.

The broader expression response offers additional connections to membrane production and cellular metabolism. Published relationships connect c-Jun to *LPIN1*, EGR1 to cholesterol-biosynthesis genes, and IER2 to an indirect change involving *ACOT2* in another cell system (18, 22, 23). In our lipid metabolism-related catalog, 25 genes increased at one or more collections, and all 13 cholesterol-biosynthesis genes examined were elevated at 6 h (**Fig. 8**). The response extended from immediate-early regulators to transcripts encoding multiple steps in a biosynthetic pathway, with little coordinated induction of interferon-stimulated genes.

The RNA measurements also require interpretation. Host mRNA abundance reflects both RNA synthesis and RNA decay (31). Continued transcription, renewed induction, and survival of previously synthesized RNA can all contribute to a late profile. At 6 h, exposed cells yielded about one-quarter as many host unique molecular identifiers (UMIs) per cell as their matched mock. This difference can include a real change in host RNA abundance as well as variation in capture. Adjustment for host UMIs can remove contributions from either source. An external RNA reference adapted to the single-cell assay could help separate these contributions as the workflow is extended to cells with recorded infection kinetics.

How does a cell receive the initial stimulus for the IER? The conventional inoculum induced *FOS* and *EGR1* in cells lacking the poliovirus receptor (PVR) (**Fig. 10**). A corresponding preparation from uninfected HeLa cells also elicited an IER, as did supernatants from producer cells given control RNA encoding fluorescent proteins (**Fig. 11**). These observations show that a recipient can mount an IER in response to a virus-free producer-cell preparation. They explain why the first host RNA changes detected after inoculation can reflect signals that accompany the virus.

Growing cultures continually exchange signals that support survival, growth, and division. Extracellular signals released by uninfected cells can accompany virus collected from the medium. Lysis can additionally release intracellular lipid mediators and growth-promoting proteins that have yet to be secreted. Lysophosphatidic acid (LPA) provides a specific example. LPA activates the *FOS* promoter in fibroblasts (32), and LoMascolo and colleagues linked LPA signaling to host lipid metabolism during CVB3 infection (33). The virus can therefore encounter a recipient whose biosynthetic activities have already been stimulated by the culture in which it is growing.

This connection suggests a role for cell lysis during virus spread. A cell that lyses early releases both virions and cellular material into the environment of cells that will be infected later. If the released material induces the IER in neighboring cells, lysis could help establish the biosynthetic conditions for subsequent multiplication. We have observed both lytic and nonlytic PV spread between individual cells (3, 10). An early lytic event could thus prepare recipients for later infection by vesicle-associated virus, giving lysis a proviral consequence even when most subsequent spread is nonlytic.

How would this response be initiated in vivo, where many susceptible cells are quiescent or differentiated? Quiescent cells retain receptors and signaling pathways that respond to extracellular cues. Gas6 signaling through AXL protected serum-deprived fibroblasts under conditions that produced little DNA synthesis (34). Viral attachment and uptake could recruit these existing signaling pathways as a new infection begins.

The attachment receptors used by enteroviruses already participate in cellular signaling. In mouse fibroblasts, Necl-5, the PVR/CD155 homolog, enhances growth-factor-induced extracellular signal-regulated kinase (ERK) activation (35). In U373MG cells, PV exposure transiently increased ERK1/2 phosphorylation, and an antibody to PVR blocked this response (36). PVR thus participates in growth-factor signaling and can transmit a cellular signal when PV attaches. The signals generated at attachment could also contribute to the IER that supports subsequent multiplication.

The coxsackievirus and adenovirus receptor (CAR) supplies a direct example connecting engagement of an enterovirus receptor to ERK. Both CVB3 and a CAR-specific antibody activate ERK following CAR ligation (37). Adenovirus fiber binding to CAR also activates ERK and induces chemokine transcription, demonstrating a transcriptional response before viral genes are expressed (38). ERK regulates immediate-early genes in response to extracellular stimuli (14, 32). Receptor engagement could therefore couple arrival of a virus particle to induction of host functions that infection will subsequently require.

Nonlytic spread offers another route for coupling uptake to host signaling. As reviewed by Moran and Starbird, TAM receptor tyrosine kinases are potential mediators of uptake of non-enveloped viruses enclosed in phosphatidylserine-rich extracellular vesicles (39). The TAM family comprises TYRO3, AXL, and MERTK. Gas6 can bridge phosphatidylserine on a membrane to a TAM receptor, promoting receptor activation and internalization. A virus-containing vesicle could consequently deliver a stimulus to the recipient while delivering its infectious cargo.

TAM signaling is directly linked to an immediate-early gene induced in our study. In murine gonadotrope cell lines, Gas6 increased *Egr1* RNA within minutes. The same study detected increased ERK phosphorylation after longer Gas6 exposure and enhancement of the rapid ERK response to gonadotropin-releasing hormone (40). Gas6 also activates TYRO3 and ERK signaling in cultured rat cortical neurons (41). Thus, a TAM ligand can induce an immediate-early gene, and TAM-linked ERK signaling functions in differentiated neurons. We propose that phosphatidylserine–Gas6–TAM signaling during vesicle-mediated spread could induce a proviral IER in recipient cells.

A conventional cytomegalovirus stock induced CCL2 in fibroblasts. A virus-free fraction retained the inducing activity, and purified virus suppressed expression (42). In a hantavirus study, interferon-λ released by producer cells accounted for induction of interferon-stimulated genes in recipients (43). How readily could readers identify such contributions in enterovirus studies? Of 41 RNA-seq reports examined, 32 had assessable methods. Only seven, 22%, documented both the producer system and the material harvested. None documented a matched uninfected producer-cell preparation as the comparator (**Table S5**). This is a substantial reporting gap that must be addressed. The producer cells, harvested material, processing, and recipient controls are part of the experiment. Reporting these details is essential to interpreting the response and reproducing the conditions under which infection is established. A comparison between virus-containing and virus-free producer-cell preparations would remove the response they share, making the untreated reference important for recognizing this activity.

*FOS* provides a functional connection between the IER and efficient PV multiplication, and the other induced regulators connect that response to biosynthetic pathways that infection requires. We propose that enteroviruses exploit the IER to help establish a cell capable of supporting subsequent genome replication and virus production. All viruses depend on their hosts for nucleotides, amino acids, and energy, and many require extensive membrane production. The contribution of *FOS* to PV multiplication may therefore exemplify a broader use of the IER by viruses. With the exposure defined, which features of an individual cell’s early response track with the time to reporter onset, and which track with the rate of accumulation that follows?

## Materials and Methods

Detailed procedures, analysis definitions, and software versions are provided in the **Supplementary Methods**. Conventional PV inocula were clarified freeze–thaw lysates of infected HeLa cells. Uninfected HeLa preparations supplied the bulk RNA-seq mock stock. Early single-cell mock samples received medium without stock. GuHCl was used at 3 mM and hydantoin at 50 µg/mL.

The early single-cell experiment comprised two tubes per condition from one HAP1 cell suspension, exposed at a multiplicity of infection (MOI) of 1 and collected at 30, 60, or 90 min. Parallel samples underwent GuHCl removal at 60 min and collection 30 or 60 min later. The independent 6-h comparison used MOI-1 PV-WT and matched mock, both hydantoin-treated, with three biological replicates per treatment. One mock with 81 recovered cells was excluded.

**Fig. 6** used original counts normalized to host UMIs alone. Partial correlations correlated residuals after regressing each measurement’s ranks on ranked total host UMIs. Normalization and testing procedures are described with their first application in Results and in the **Supplementary Methods**.

WT and PVR KO recipients received three HeLa preparations or eight HAP1 producer-cell supernatants (**Fig. 11A** and **Table S4**). Preparations included material from uninfected, infected, and RNA-electroporated cells. Recipients received matched preparation volumes under serum-free conditions unless indicated. Untreated recipients supplied the preexposure reference.

Bulk RNA-seq technical correction used repeated sequencing of eight lysates (25). Repeat measurements were averaged, and responses were expressed relative to two untreated references per genotype. Time courses and preparation comparisons with one lysate per condition were descriptive.

RT-qPCR used three independent experiments with separate cell thaws. Technical duplicates were averaged, without reference-gene normalization. Induction was mean mock Ct minus sample Ct for equal RNA-input volumes. At 60 min, one-sample t tests assessed induction and paired t tests compared genotypes. The six P values were unadjusted. Supernatant PV RNA was measured in technical triplicate, and LDH measurements used three assay wells per preparation.

Single-cell reporter imaging used two independent experiments (1, 2). The displayed experiment contained 529 WT and 451 *FOS* KO cells. Two-sided unpaired Welch tests allowed unequal variances, with unadjusted P values. Infectious yield used three biological replicates per genotype. Replicon assays reported raw luciferase activity, with one of three independent experiments shown (10).

TEM assessed membrane profiles qualitatively, with at least five fully imaged cells per genotype and one grid per genotype per experiment (9, 30).

## Data availability

The sequencing data reported here are deposited in the NCBI Gene Expression Omnibus: the single-cell RNA sequencing data as series GSE358447 and the bulk RNA sequencing data as series GSE358446. Processed count matrices accompany each series. Both series are held private until publication. Analysis code is available at https://github.com/jrniels/nielsen2026-poliovirus-hap1.

## Acknowledgments

We thank the UNC Advanced Analytics Core, supported by the Center for Gastrointestinal Biology and Disease (P30 DK034987), for single-cell library preparation and sequencing services. The co-authors acknowledge the Microscopy Core Facility, Huck Institutes of the Life Sciences, University Park, PA (RRID:SCR_024457) for use of the TEM sample preparation and imaging facilities, and Dr. Gang (Greg) Ning for preparing the samples.

## Author contributions

Joshua R. Nielsen: Conceptualization, Data curation, Formal analysis, Investigation, Methodology, Software, Validation, Visualization, Writing – original draft, Writing – review and editing. David Aponte-Díaz: Formal analysis, Investigation, Methodology, Visualization, Writing – original draft, Writing – review and editing. Mohamad Sotoudegan: Formal analysis, Investigation, Software, Validation, Visualization, Methodology, Supervision. Tongjia Ella Kang: Investigation. Brent E. Allman: Formal analysis, Methodology, Software, Visualization. Claus O. Wilke: Formal analysis, Methodology, Supervision. Craig E. Cameron: Conceptualization, Funding acquisition, Methodology, Project administration, Resources, Supervision, Writing – original draft, Writing – review and editing.

## Use of artificial intelligence

Large language model assistants (Claude, Anthropic; ChatGPT, OpenAI) were used in preparing this work: to write and translate analysis and figure-plotting code; to draft figure legends, table captions, and passages of Materials and Methods, which the authors then edited and approved; and to check consistency between the text, the figures, and the underlying data. The authors ran and verified every analysis against the primary data. No artificial intelligence tool is an author, and the authors take full responsibility for the content of this manuscript.

## Supplemental material

The **Supplementary Methods** file contains the complete detailed Materials and Methods. The supplemental workbook contains **Tables S1–S5**, with supporting data and notes as labeled sections within each table’s tab. **Figures S1–S7** and their legends are included in this reviewer copy. Supplementary Methods and Tables S1–S5 are provided in “Nielsen mBio 2026 supplemental methods.pdf” and “Nielsen mBio 2026 supplemental tables S1-S5.xlsx,” respectively.

## Figure and table legends

**Figure S1.**
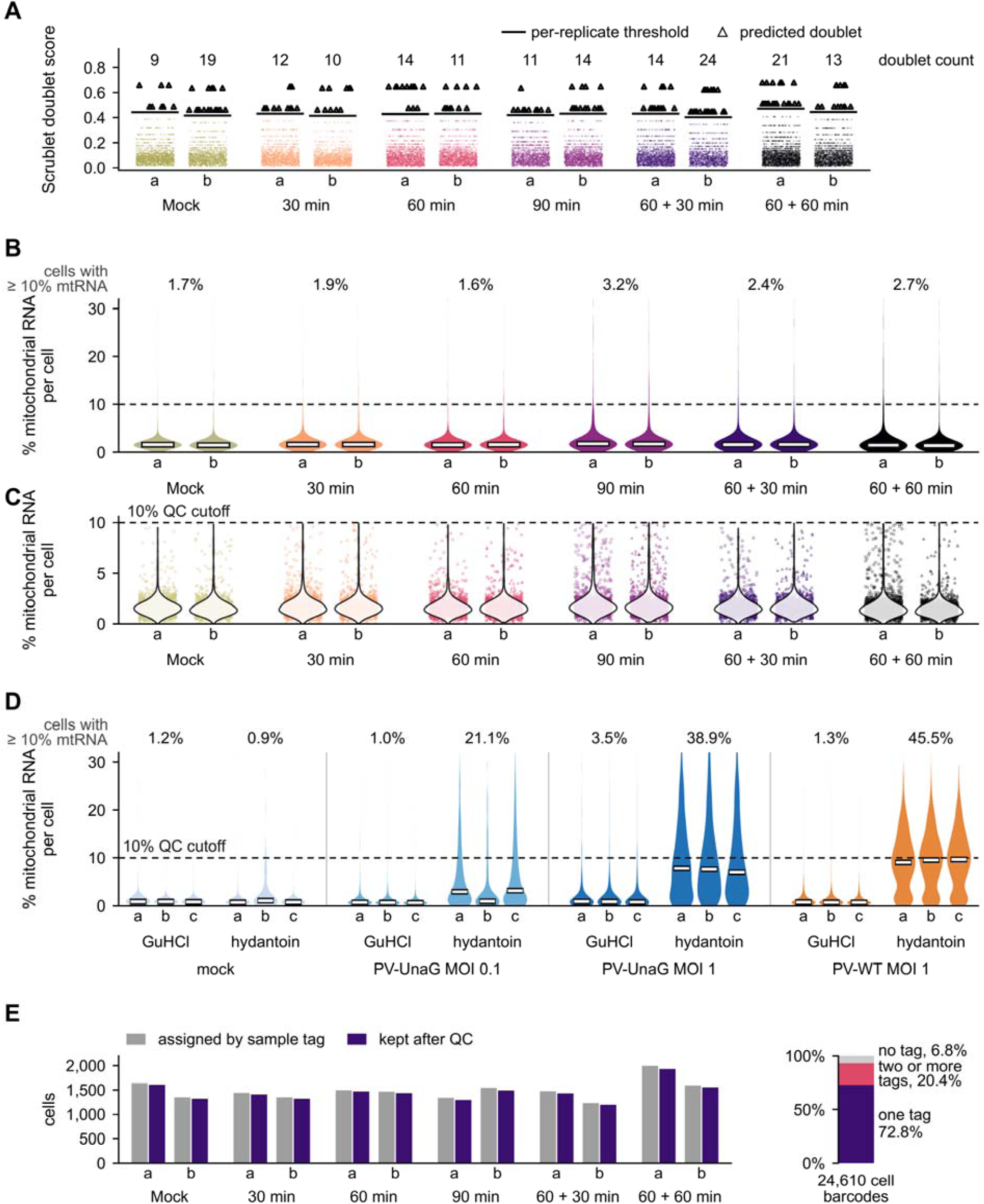
Doublet detection, mitochondrial RNA, and recovery of cells for scRNA-seq. **(A)** Scrublet scores for the 17,517 cells within the transcript-count and mitochondrial RNA bounds, before application of the 500-gene threshold. The 172 cells flagged as possible within-sample doublets (0.98%) were retained. None fell below the 500-gene threshold in **Fig. S2B**. Possible doublets were identified using a separate Scrublet threshold for each sample (44). **(B)** Percentage of captured UMIs assigned to mitochondrial transcripts in the 17,925 cells assigned to a single sample tag in the early experiment, before quality-control filtering. **(C)** The same measurement after filtering, displayed by condition and replicate sample. Cells with at least 10% mitochondrial RNA were excluded. A total of 17,517 cells passed the transcript-count and mitochondrial RNA bounds, and 17,476 remained after the 500-gene threshold. **(D)** Mitochondrial RNA in the earlier experiment at 6 h. Cells received mock treatment, PV-UnaG at multiplicity of infection (MOI) 0.1 or 1, or PV-WT at MOI 1, with GuHCl or hydantoin. Each treatment had three replicate samples. Panel D includes all cells called by Cell Ranger before quality-control filtering. Bars show replicate medians, and the dashed line marks the 10% threshold. **(E)** Cell recovery by sample tag before and after quality control, together with the numbers of cell-associated barcodes assigned one tag, more than one tag, or no tag. A single tag identifies the sample of origin. Multiple tags indicate a possible cross-sample multiplet. Barcodes without a tag cannot be assigned to a sample.

**Figure S2.**
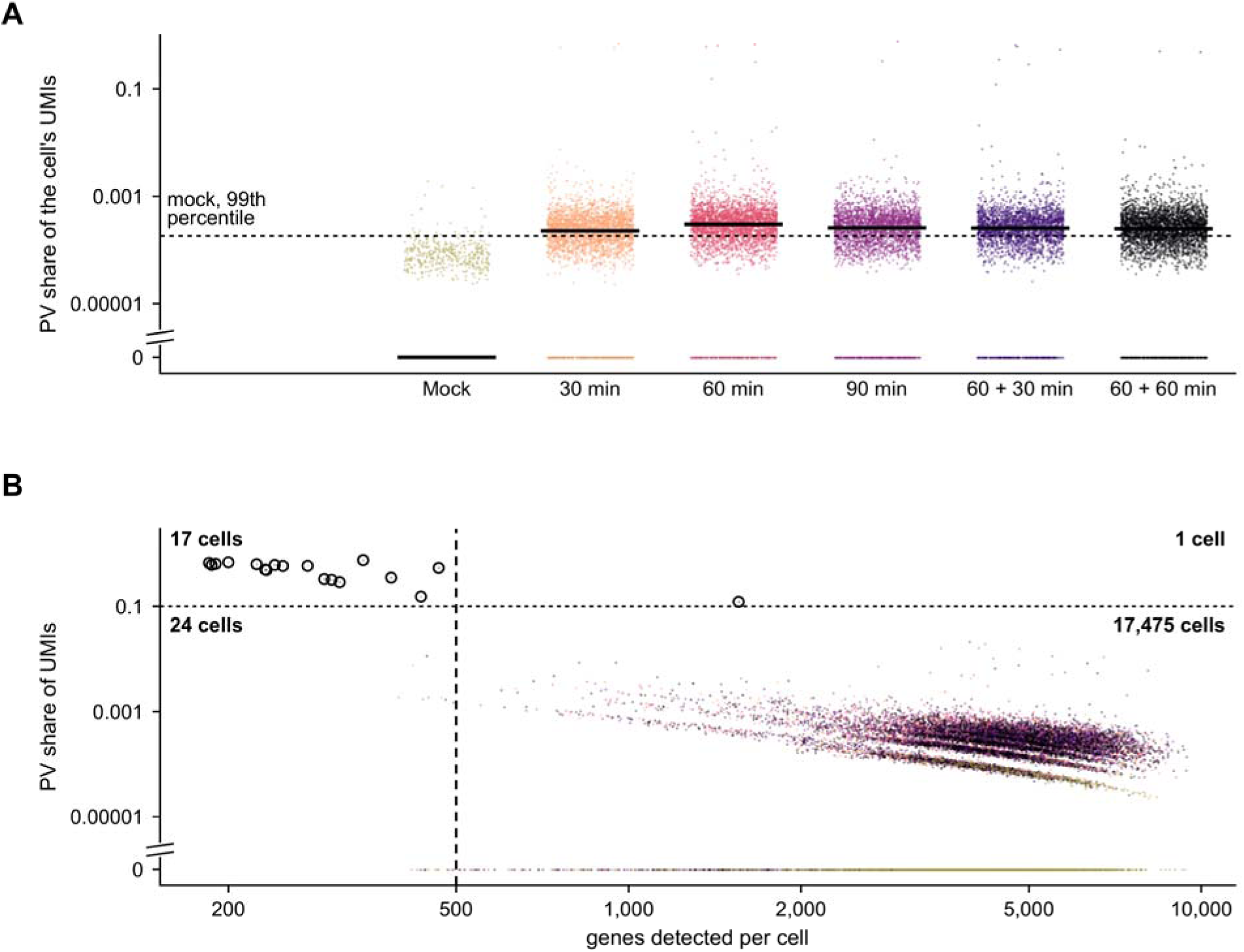
Ambient PV RNA and the minimum number of genes detected per cell. **(A)** PV RNA as a fraction of each cell’s unique molecular identifiers (UMIs), displayed by condition. UMIs distinguish captured RNA molecules from copies generated during amplification. The 99th percentile of the PV UMI fraction in mock-cell droplets provides a reference for background PV RNA from the surrounding suspension. **(B)** PV RNA fraction plotted against the number of genes detected in each of the 17,517 cells within the transcript-count and mitochondrial RNA bounds. Cells to the left of the vertical dashed line had fewer than 500 detected genes and were excluded. Forty-one cells fell below this threshold. Twenty-four contained little or no PV RNA, including 16 with none detected and eight with PV RNA at no more than 1.2% of their UMIs. The remaining 17 belonged to the group of 18 cells in which PV RNA accounted for at least 10% of UMIs. None of the Scrublet-flagged cells fell below the threshold.

**Figure S3.**
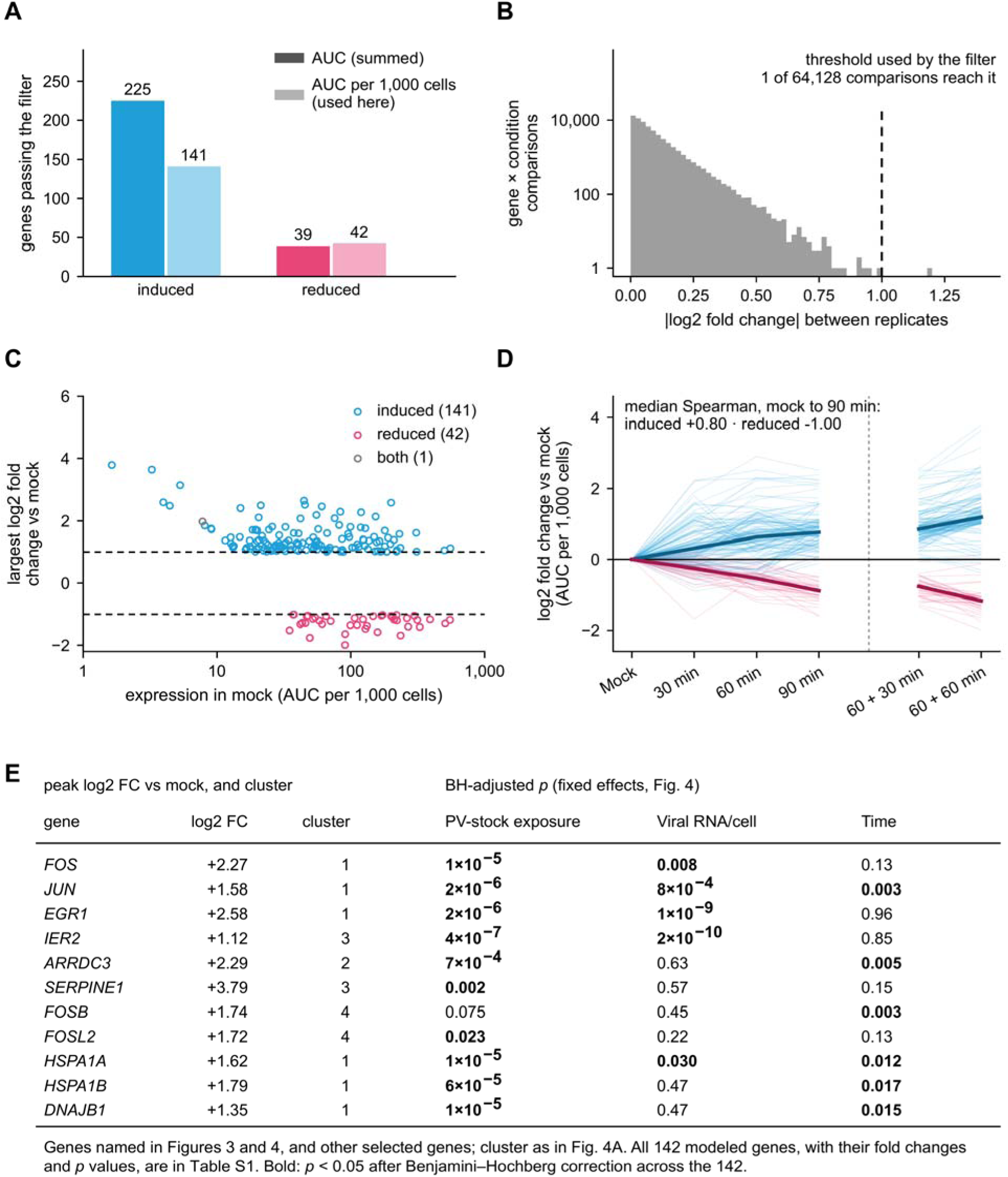
Direction and consistency of genes selected by the AUC criterion. The selection criterion in Fig. 3 identified 184 genes. Of these, 141 met the criterion for an increase only, 42 for a decrease only, and one for both, in different conditions. The 142 genes that increased in at least one condition were carried into mixed-effects modeling. **(A)** Numbers of induced and reduced genes selected before and after expressing AUC per 1,000 cells and applying the pseudocount-adjusted fold-change criterion. The numbers changed from 225 to 141 induced genes and from 39 to 42 reduced genes. **(B)** Application of the same criterion to the two samples within each condition. One of 64,128 gene-by-condition comparisons reached a twofold difference. **(C)** Induced, reduced, and bidirectional genes plotted by mock AUC per 1,000 cells and largest log_2_ fold change relative to mock. **(D)** Spearman correlation between each gene’s AUC per 1,000 cells and condition rank, with mock first and the exposed collections ordered by elapsed time (30, 60, and 90 min). Positive values indicate increasing expression across the ordered series, and negative values indicate decreasing expression. Medians are shown for the induced and reduced sets. **(E)** Selected genes among the 142 modeled genes, with the cluster assignment from Fig. 4A, peak log_2_ fold change relative to mock, and Benjamini–Hochberg-adjusted P values for the three displayed model effects. Adjusted P values below 0.05 are bold. The complete set of 142 genes is provided in **Table S1**.

**Figure S4.**
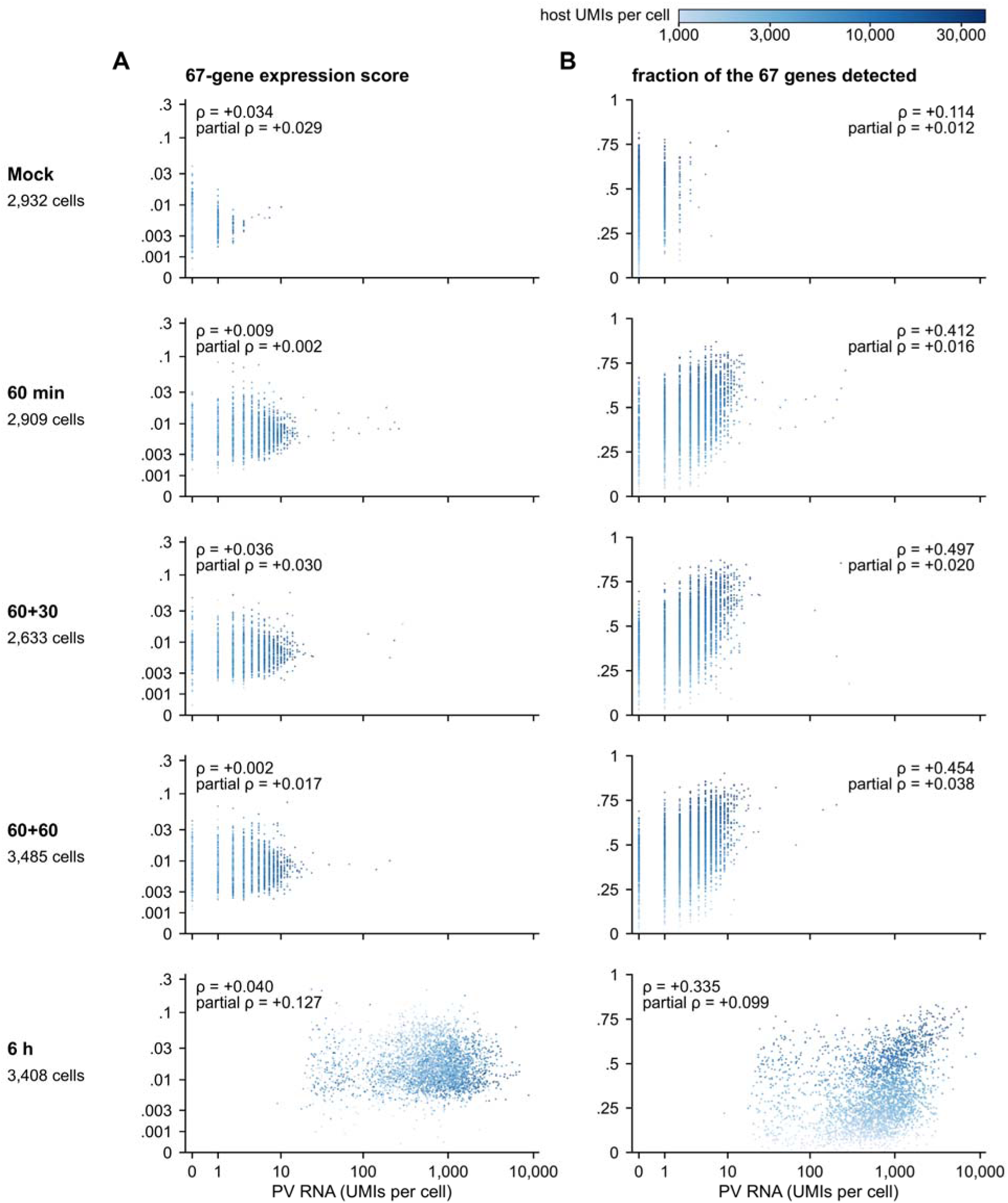
Associations between the two host measures and PV RNA before and after adjustment for host UMIs. Each point represents one cell in the indicated collection, colored by the number of captured host UMIs. **(A)** The 67-gene expression score defined in Fig. 6B, plotted against captured PV RNA. **(B)** The fraction of those genes with at least one captured UMI, plotted against PV RNA. Vertical jitter separates overlapping fraction values. Cells without captured PV RNA are plotted at zero. Spearman’s ρ summarizes the rank association within a collection, with samples pooled within that collection. To obtain partial ρ, the ranks of each host measure and captured PV RNA were adjusted for the rank of total host UMIs recovered per cell, and the residuals were correlated. The early collections have two samples each. The separate 6-h experiment has three exposed samples and two retained mock samples. Cell numbers are given in the figure.13

**Figure S5.**
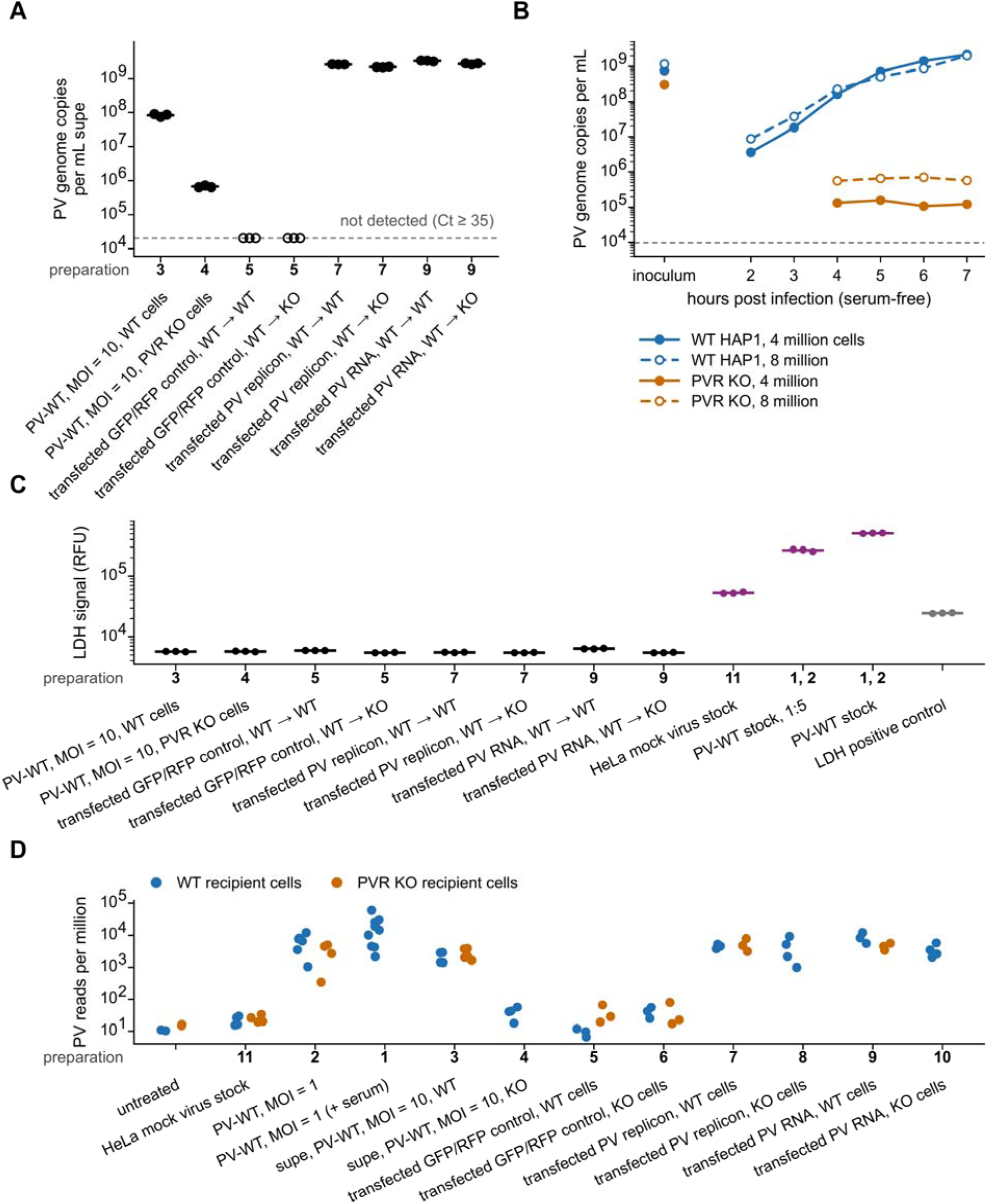
PV RNA and lactate dehydrogenase measurements characterize the preparations used for bulk RNA-seq. **(A)** PV RNA genome equivalents per milliliter in preparations 3, 4, 5, 7, and 9, measured in three technical assay wells per supernatant by RT-qPCR relative to a PV RNA standard curve. Open symbols identify preparations with Ct ≥ 35, plotted at the detection floor. **(B)** PV RNA in serum-free supernatants collected over the early hours after exposure of WT or *PVR* KO HAP1 producer cells, at the two cell densities indicated. **(C)** Lactate dehydrogenase assay fluorescence for the supernatant preparations, stock lysates, and kit positive control. Points show the unadjusted fluorescence from three separate assay wells per preparation. Each well’s value is the average of 10 instrument readings. The lactate dehydrogenase signal serves as an indicator of producer-cell lysis. **(D)** PV reads per million in each bulk RNA-seq library, grouped by preparation and recipient genotype.

**Figure S6.**
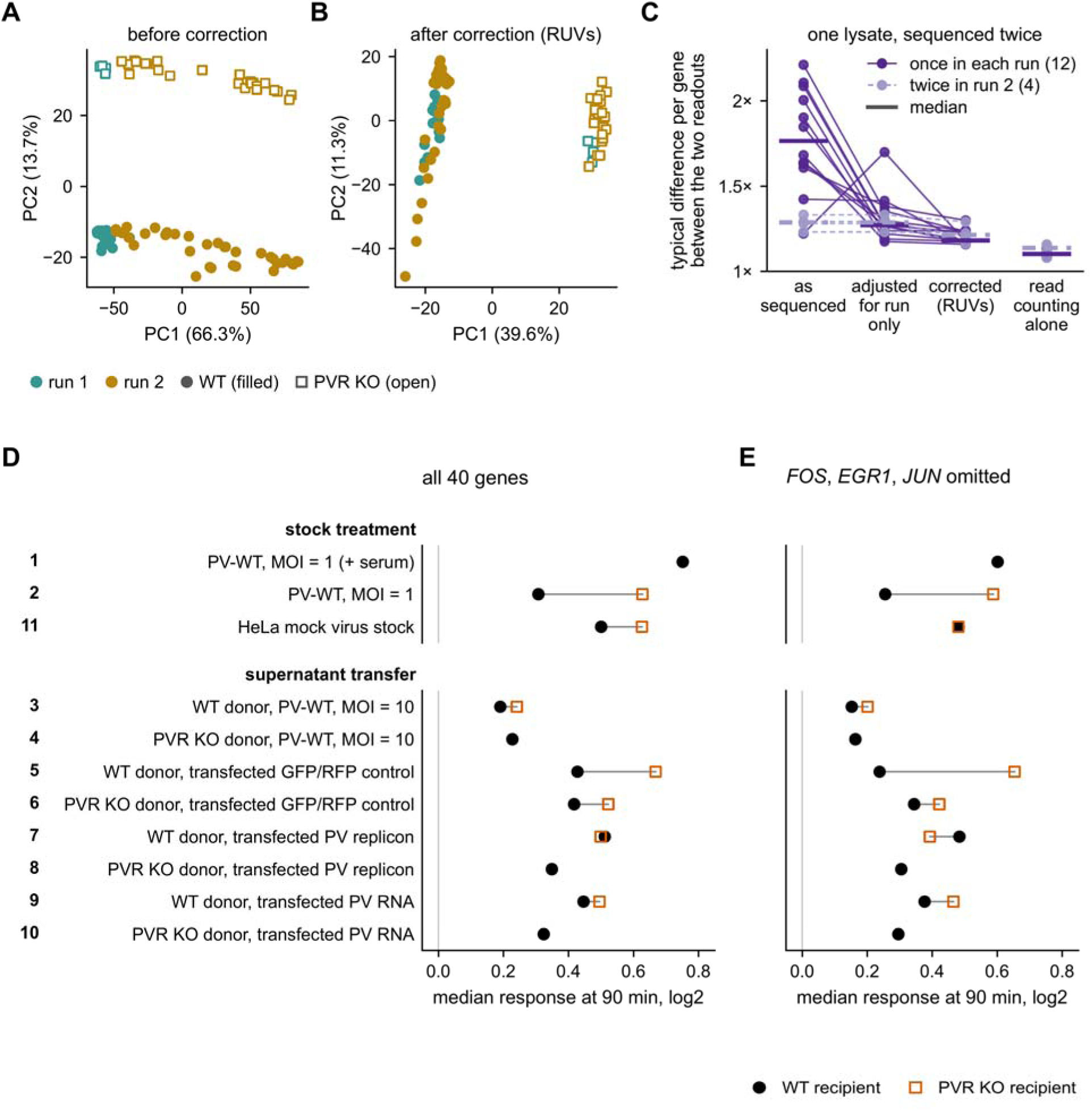
Correction of technical variation improves agreement between repeated RNA measurements. **(A)** Principal component 1 (PC1) against PC2 before correction, colored by sequencing run. Filled symbols represent WT and open symbols *PVR* KO cells. **(B)** The same analysis after RUVs correction with one technical factor (k = 1). The corrected PC1 accounts for 39.6% of total variation and separates recipient genotypes. Sequencing run accounts for 6% of variance along PC1 after correction, compared with 47% before correction. RUVs estimates technical variation from repeated measurements of the same biological material (25). **(C)** Fold differences in RNA abundance between repeat sequencing measurements of the same lysate, summarized across 8,483 genes with at least 20 reads in every library. Each point is 2 raised to the root-mean-square difference in log_2_(CPM + 1) for that pair. The first three columns show the original measurements, the run-only adjustment, and the RUVs correction. The fourth gives the same quantity expected from Poisson sampling alone. Purple points represent 12 pairs sequenced in different runs, and light purple points four pairs sequenced within run 2. Lines connect the same pair across corrections, and bars mark medians across library pairs. For each lysate, we estimated the correction from the other lysates and applied it to the withheld measurements. **(D)** Median 90-min response across the 40 immediate-early genes for each preparation–recipient combination. **(E)** The corresponding median across the remaining 37 genes after *FOS*, *JUN*, and *EGR1* were removed. *IER2* was absent from the external gene list. The median 90-min response remained positive for each preparation–recipient combination after the three genes were omitted.

**Figure S7.**
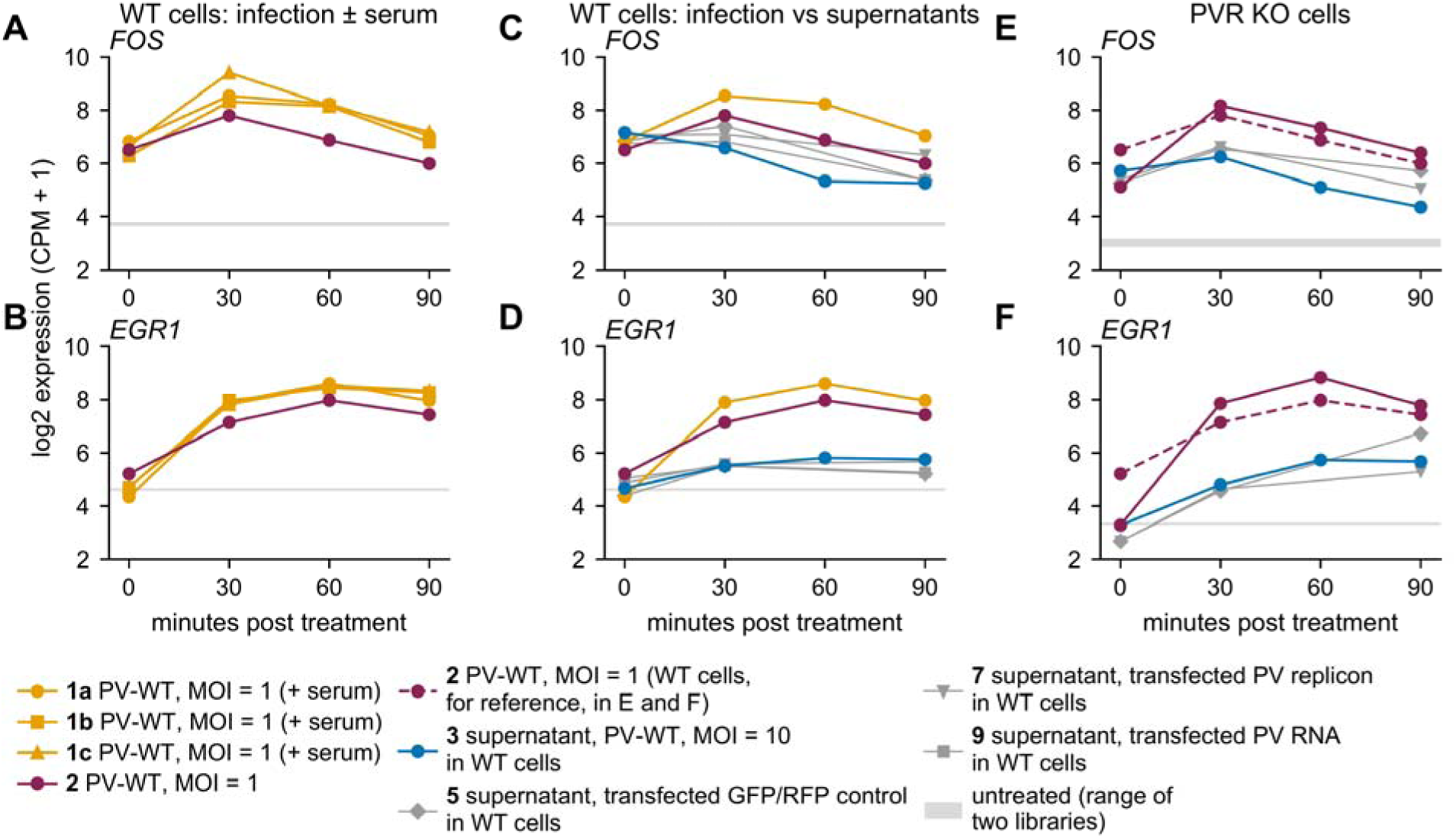
*FOS* and *EGR1* RNA in untreated cells and after exposure to the indicated preparations. (A, C, **E)** *FOS* and **(B, D, F)** *EGR1* expression across the indicated preparation–recipient combinations. Values are corrected log₂(CPM + 1). The gray band spans the two untreated libraries of the same genotype. Symbols identify the individual series shown in the key. The 0-min sample was collected immediately after adding and mixing the preparation, followed by placement on ice. Each time-course series was sequenced within one run. Additional series with fewer than three collection times were excluded. These time courses are descriptive.

**Table S1. Expression summaries and mixed-effects estimates for the 142 modeled genes.** The “fold changes” section identifies induced and bidirectional genes and gives AUC per 1,000 cells, log_2_ fold change relative to mock in each condition, and the peak fold change and its condition. The “mixed effects” section gives each gene’s cluster in **Fig. 4A** and its coefficient, P value, and Benjamini–Hochberg-adjusted P value for each of five effects. For each effect, we adjusted the P values across the 142 genes. The “about” section defines the columns.

**Table S3. Induction of the 67 host genes after PV inoculum exposure.** The workbook gives expression values and induction results for the 67 genes listed in Table 1. The tab contains the main table and the “values” and “about” sections. The workbook lists the comparisons in which each gene met the induction criterion.

**Table S4. Sample key for the 80 bulk RNA-seq libraries.** For each library, the table gives the preparation, the genotype of the cells sequenced, the collection time, the sequencing run, the aliquot, and the figures that use the library. The key links the preparation–recipient comparisons in **Fig. 11** to the time courses and technical comparisons in **Figs. S5–S7**.

**Table S5. Reporting of inoculum preparation and recipient controls in 41 enterovirus RNA-sequencing studies**.

