## Supplemental Methods for "Early gene expression during poliovirus infection and its dependence on inoculum preparation: A cautionary tale"

### Supplementary Methods


Nielsen et al.


#### Materials and Methods

##### Cell culture

Wild-type HAP1 cells and HAP1 cells lacking *PVR* or *FOS* were obtained from Horizon Discovery and cultured according to the manufacturer’s recommendations in Iscove’s modified Dulbecco’s medium (IMDM; Gibco) supplemented with 10% heat-inactivated fetal bovine serum (FBS; Atlanta Biologicals/R&D Systems) and 1% penicillin–streptomycin (P/S; Gibco). HeLa cells (CRM-CCL-2; ATCC) were cultured in Dulbecco’s modified Eagle’s medium:Ham’s nutrient mixture F-12 (DMEM:F12; Gibco) with 10% heat-inactivated FBS and 1% P/S. All cultures were maintained at 37 °C with 5% $CO_2$.

##### Viruses, reporter constructs, and controls

Recombinant wild-type and reporter PV constructs were produced as described previously (1). PV-miRFP670nano3 was used for the early scRNA-seq experiment, PV-eGFPpv for the single-cell infection assay, and PV-WT unless otherwise stated. A subgenomic replicon encoding firefly luciferase (PV-RLuc) was used to measure reporter activity after RNA delivery. The pMO-WT construct was used to produce PV-WT stocks. BiCis is a bicistronic reporter construct with no PV genome elements. BiCis, pMO-WT, and PV-RLuc RNAs were electroporated into producer cells to produce the supernatants used in the bulk RNA-seq experiment.

The conventional PV inocula examined here were clarified freeze–thaw lysates of infected HeLa cells. For bulk RNA sequencing, the mock stock was a preparation from uninfected HeLa cells. The mock cells in the early single-cell experiment received medium without stock. **Fig. 11A** and **Table S4** identify the producer and recipient cells for the bulk comparisons.

#### Reagents

Guanidine hydrochloride (GuHCl; Sigma) was used at 3 mM to inhibit PV genome replication. 5-(3,4-dichlorophenyl)methylhydantoin (Enamine), referred to here as hydantoin, was used at 50 µg/mL to inhibit postreplication steps in the viral life cycle.

#### Early single-cell RNA sequencing

##### In vitro infections

WT HAP1 cells were revived from a manufacturer stock and passaged twice according to the manufacturer’s protocol. Cells were dissociated with TrypLE Express (Gibco), passed through a 30 µm filter, and counted with a Countess 3 (Invitrogen). For each condition, two tubes received 1 mL each of a suspension containing $10^6$ cells/mL. All 12 samples came from the same cell suspension. Tubes were rotated at 37 °C before and after inoculum addition. Inoculations were staggered in reverse order of incubation duration so that all samples could be collected simultaneously. Both tubes for each exposed condition received PV-miRFP670nano3 at an MOI of 1 and GuHCl at a final concentration of 3 mM. Mock tubes received medium containing 3 mM GuHCl without virus stock and underwent the same handling. At 60 min, samples designated 90 min, 60+30 min, 60+60 min, and mock were centrifuged at 300 × g for 5 min at room temperature. Medium was gently removed and replaced with 1 mL of fresh medium with or without GuHCl, as specified for each condition. At collection, all tubes were placed on ice simultaneously and centrifuged at 300 × g for 5 min at 4 °C.

#### Sample labeling and library preparation

Each sample was labeled with a 10x Genomics Cell Multiplexing Oligo (CMO) according to the manufacturer’s protocol and resuspended in 200 µL. Subsequent processing through sequencing submission was performed at the UNC Advanced Analytics core. Cell count and viability were measured for each sample with a LUNA-FX7 Automated Cell Counter (Logos Biosciences). The 12 samples were pooled, passed through a 30 µm filter, and counted again. A total of 20,000 pooled cells were loaded into a 10x Genomics Chromium Controller for single-cell isolation, lysis, and reverse transcription. cDNA quality was assessed with a Bioanalyzer High Sensitivity DNA Assay (Agilent). Libraries were prepared using the 10x Genomics Universal 3' Gene Expression v3.1 Dual Index Chemistry protocol with Feature Barcoding Technology, and library DNA quality was assessed before sequencing. SeqMatic sequenced the libraries on an Illumina NovaSeq X Plus with a 1.5B flow cell and 28 + 90 bp reads.

#### Single-cell RNA-seq analysis

##### Read processing and normalization

To count host transcripts and cell-associated poliovirus (PV) RNA in the same cell, we processed the FASTQ files with Cell Ranger multi 8.0.1 (10x Genomics) against a combined human (hg38) and PV Mahoney (GenBank V01149.1) reference. We imported the filtered feature-barcode matrix for each sample into Python 3.12.5 and used Scanpy 1.12.1 and AnnData 0.12.14 for analysis (2). We identified mitochondrial genes by the MT- prefix. Of the 17,925 cells assigned to a single sample tag, 17,476 had at least 500 detected genes, fewer than 70,000 unique molecular identifiers (UMIs), and less than 10% mitochondrial UMIs. These cells supplied the early expression measurements (**Fig. 2C**, **Fig. S1**, and **Fig. S2**).

For the expression-density plots and area under the curve (AUC), we divided each gene’s UMI count by the cell’s total UMI count across all features, including PV, multiplied by 10,000, and took log(1 + normalized count). For the density plots, we pooled the two samples per condition and included cells with zero captured UMIs for the gene. We estimated each distribution with a Gaussian kernel (SciPy 1.17.1) and scaled its peak density to 1. To report the percentage of cells with detectable expression, we counted cells with at least one UMI for the gene and divided by the number of quality-filtered cells in that condition. We made the plots in Matplotlib 3.10.9.

#### Cell quality and doublet detection

Cell Ranger multi assigned each cell-associated barcode to one, several, or no CMO tags. We retained barcodes with a single tag. Two cells from the same sample can carry the same tag, so we also scored possible within-sample doublets with Scrublet 0.2.3 (3). Scrublet estimated a separate threshold for each sample (range, 0.403–0.472). Of the 17,517 cells that met the UMI and mitochondrial RNA cutoffs, 172 (0.98%) were flagged as possible doublets. All 172 also met the 500-gene cutoff.

To see whether possible doublets affected gene selection, we repeated the analysis with and without the flagged cells. We made this comparison before applying the 500-gene cutoff, when 187 genes met the selection criteria. Genes that changed classification were close to the twofold cutoff. *FOS*, *JUN*, *EGR1*, and *IER2* met the criteria in both analyses. We retained the flagged cells. After applying the 500-gene cutoff, 184 genes met the criteria in the final dataset.

Pooling the 12 samples before droplet generation could allow free PV RNA from the suspension to enter droplets containing mock cells. To estimate this background, we calculated the fraction of UMIs assigned to PV in each mock-cell droplet and used its 99th percentile as the ambient RNA reference. We classified a droplet as PV-dominated if PV accounted for at least 10% of its UMIs (**Fig. S2**).

#### Area under the curve and selection of responsive genes

For each gene, we ordered cells within a condition from lowest to highest normalized expression. We integrated the resulting curve by the trapezoidal rule with unit spacing between successive cells (SciPy 1.17.1). Because recovery ranged from 2,633 to 3,485 cells per condition, we expressed the area per 1,000 cells. A larger area can reflect detection of the transcript in more cells, greater abundance in the cells where it is detected, or both.

We selected protein-coding genes with a raw AUC of at least 100 in any of the six conditions, including mock, and an absolute $\log_2$ fold change of at least 1 in at least one exposed condition. We calculated fold change as $\log_2[(\text{exposed AUC per 1,000 cells} + 1)/(\text{mock AUC per 1,000 cells} + 1)]$. Of the 184 genes selected, 141 met the cutoff only for an increase, 42 only for a decrease, and one for an increase in one condition and a decrease in another (**Fig. S3**). We fitted mixed-effects models to the 142 genes that increased in at least one condition (**Table S1**). For these genes, **Fig. 3C** plots the largest $\log_2$ fold change at 30, 60, or 90 min against mean $\log_2$ AUC per 1,000 cells.

#### Enrichment of Hallmark gene sets

We asked whether any of the 50 MSigDB Hallmark gene sets (h.all.v2026.1.Hs.symbols) contained more of the selected genes than expected by chance (4). We tested the induced and reduced lists separately using hypergeometric tests. Only genes in at least one Hallmark set contributed to the selected lists and the background. For each list, we adjusted the 50 $P$ values by the Benjamini–Hochberg procedure (5).

#### Agreement between samples and changes across time

We first applied the gene-selection criteria to the two samples within each condition. Only one of 64,128 gene-by-condition comparisons met the criteria (**Fig. S3B**). We then asked whether expression tended to rise or fall with time. For each gene, we calculated Spearman’s correlation between AUC per 1,000 cells and condition rank, ordering mock first and the 30-, 60-, and 90-min collections by elapsed time (**Fig. S3D**). A positive coefficient indicates that expression tended to increase across the series.

#### Normalization for mixed-effects models

Single-cell RNA counts depend on capture efficiency as well as the expression of each gene. We used Sanity 1.1.2 to infer normalized log expression for the 17,476 post-quality-control cells from the Cell Ranger count output (6). Sanity models RNA capture as a Poisson sampling process and estimates underlying expression while accounting for sampling noise. For cell $c$ and gene $g$, relative expression activity is represented as

$$\alpha_{gc} = \frac{a_{gc}}{\Sigma_{g'} a_{g'c}}$$

Here $a_{gc}$ denotes underlying gene-expression activity. Dividing $a_{gc}$ by the summed activities of all genes gives the relative activity for that gene in the cell. Sanity uses the observed counts to infer log relative expression and its uncertainty. We used the inferred $\log(\overrightarrow{\alpha_g})$ values as the response variable in the mixed-effects models.

#### Mixed-effects models

Cells collected in the same sample share experimental conditions. We therefore used mixed-effects models to relate normalized log expression, $\log(\overrightarrow{\alpha_g})$, to the study variables while allowing baseline expression to vary among replicate samples. The equations below use model-formula notation. We fitted three models. The first compares the sampled conditions, each defined by treatment and collection time. The second estimates changes with elapsed time and GuHCl removal. The third estimates the association between host expression and the amount of PV RNA recovered per cell.

$$log(\alpha_{gc}) = s_i + (1|r_j)$$

Here $s_i$ identifies the sampled condition, and $(1|r_j)$ denotes a random intercept for the replicate sample. The second model includes elapsed time, GuHCl removal, and their interaction. Including the interaction allows each group to have its own slope for expression versus time.

$$log(\alpha_{gc}) = t_i * c_i + (1|r_j)$$

Here $t_i$ is the elapsed time and $c_i$ indicates whether GuHCl was removed. Mock samples were excluded from this model. The third model asks whether host expression is associated with the amount of PV RNA recovered per cell.

$$log(\alpha_{gc}) = v_{gc} + (1|r_j)$$

Here $v_{gc}$ represents the cell’s normalized log expression of the PV genome. Mock samples were excluded from this model.

We fitted the models in R 4.4.0 using lme4 1.1-38 (7) and afex 1.5-1 (8). For each fixed effect, we tested whether its coefficient differed from zero using the $t$ test in lmerTest 3.2.1 with Satterthwaite degrees of freedom (9). We applied the Benjamini–Hochberg adjustment across the 142 genes separately for each effect (5). The significance threshold was 0.05. In subsequent gene-selection analyses, $q$ denotes a Benjamini–Hochberg-adjusted $P$ value.

The three models estimate five effects. **Fig. 4** shows the effects of exposure, cell-associated PV RNA, and time. The 30-min exposed collection was the reference in the condition model. We reversed the sign of the mock coefficient so that a positive exposure estimate indicates higher expression at 30 min than in mock. A positive viral-RNA coefficient indicates higher host expression in cells with more recovered PV RNA. We centered elapsed time at 90 min by subtracting 90 from each collection time in minutes. The time coefficient gives the change per minute in the presence of GuHCl, the removal coefficient gives the difference between groups at 90 min, and the interaction gives the difference between their slopes. For display, we multiplied the time coefficient by 60 to express change per hour. We multiplied the viral-RNA coefficient by the difference in mean normalized log PV expression between exposed and mock cells.

We ordered the genes and effects in **Fig. 4A** by complete-linkage hierarchical clustering, using Euclidean distances between the displayed fixed-effect estimates without further standardization. We divided the gene tree into the largest number of clusters up to four that left at least three genes per cluster. This gave four clusters among 142 genes. **Fig. 4D and E** show their effect estimates and expression time courses. For each cluster, a one-sided hypergeometric test asked whether it contained more genes from the Hallmark TNF-α signaling via NF-κB set than expected from the 142 modeled genes. The four cluster-enrichment *P* values are unadjusted.

#### Temporal classes after guanidine removal

We compared four collections comprising 11,959 cells in all (mock, 60 min, 60+30 min, and 60+60 min). We calculated AUC per 1,000 cells separately for each gene in each sample. Among 18,902 protein-coding genes, 11,908 had a mean AUC of at least 10 per 1,000 cells. We compared these genes across all six pairs of collections using limma moderated *t* tests on $\log_2(\text{AUC per 1,000 cells} + 1)$ (10). These tests borrow information across genes to estimate the variance of each gene. One Benjamini–Hochberg adjustment covered the six comparisons for all 11,908 genes (5). We retained 1,348 genes whose expression exceeded mock at both 60+30 and 60+60, with $q < 0.05$ at each collection (**Fig. 5** and **Table S2**).

The pairwise comparisons distinguished four patterns. Class 1 genes were elevated at 60 min and showed no significant difference among the three exposed collections. Class 2 genes were also elevated at 60 min and differed among exposed collections. Expression increased at both successive steps in class 2A. Class 2B comprised the other profiles with a significant difference among exposed collections. Class 3 genes first differed significantly from mock at 60+30. In **Fig. 5C**, gray curves show individual genes and black curves show the class medians. Each colored curve gives a representative gene’s mean and 95% confidence interval. We calculated the interval as the mean ± the moderated standard error multiplied by the 97.5th percentile of the $t$ distribution used in the moderated test.

#### Comparisons with matched mock samples in the early and 6-h experiments

We examined a set of 123 genes associated with the immediate-early response, lipid metabolism, stress, infection, or cell death (**Figs. 7–9**). Of these, 98 were specified in advance; the remaining 25 came from a larger predefined lipid-related set and were included because they increased with an adjusted P value below 0.05 in at least one comparison (**Fig. 8B**). Each group had a mock from the same experiment. Both groups in the independent 6-h experiment received hydantoin. The three 6-h mock samples yielded 993, 81, and 1,451 cells after filtering. We excluded the sample with 81 cells. We compared $\log_2(\text{AUC per 1,000 cells} + 1)$ with limma moderated $t$ tests (10) and adjusted $P$ values by the Benjamini–Hochberg procedure. A gene qualified if expression exceeded its matched mock ($q < 0.05$) at 60 min, at both postrelease collections, or at 6 h. The 67 genes that met at least one criterion are listed in **Table 1** and **Table S3**. For the target-gene comparisons in Fig. 7, asterisks come from limma moderated t tests on $\log_2(\text{AUC per 1,000 cells} + 1)$ against the mean of the experiment’s own mock samples, with one Benjamini–Hochberg adjustment per comparison over the genes shown and the 6-h samples first thinned to a common depth.

We matched sequencing depth for the 6-h AUC comparison because the exposed cells yielded fewer host UMIs per cell than their matched mock. The target was the fifth percentile of total UMIs per cell across the 6-h cells. We excluded cells below the target and randomly thinned the counts in the remaining cells to that common depth, sampling from all UMIs, host and viral. We report the means of 20 draws. We compared $\log_2$(AUC per 1,000 cells + 1) with the matched mock using limma moderated *t* tests and a Benjamini–Hochberg adjustment. The expression score in **Fig. 6** uses original counts and a host-only denominator. Its partial correlations adjust for total host UMIs.

#### Host-normalized pseudobulk comparisons

The comparisons in **Fig. 7C, D, and E** use the per-sample AUC described above, whereas those in **Fig. 8B** and **Fig. 9** use host-normalized pseudobulk expression. Each observation is a sample. Pseudobulk counts are the sum of raw UMIs across a sample’s cells that passed quality filtering, with viral reads excluded. We divided each sample’s counts by a size factor calculated by the median-of-ratios method over the 13,319 host genes detected in all 14 samples and rescaled to a geometric mean of 1 across samples. A gene entered a contrast when the exposed and mock samples together contributed at least 10 UMIs. We added 0.5 before log transformation to include zero values and compared $\log_2$(host-normalized pseudobulk + 0.5) between exposed samples and their matched mock by two-sided Welch *t* tests. The test allows the two groups to have different variances. For **Fig. 8B** and **Fig. 9**, one adjustment covered 3,069 finite tests across 557 catalog genes and six contrasts. These adjusted values determine the asterisks in the figures. The 67-gene selection in **Table 1** and **Table S3** uses the AUC comparisons described above.

#### Expression of the 67-gene panel in individual cells

To calculate the panel expression score, we used the original counts for each cell. For each of the 67 genes, we expressed its abundance as UMIs per 10,000 host UMIs, then divided by that gene’s mean across the pooled cells in the matched mock. All 67 mock means were nonzero. We summed the resulting 67 ratios for each cell. For **Fig. 6B**, we divided the sum by the sum of the 67 gene-specific maxima across all cells. The maximum for one gene can occur in a different cell from the maximum for another. We also counted how many of the 67 genes had at least one captured UMI in each cell and divided that count by 67 to obtain the fraction detected (**Fig. 6C** and **Fig. S4B**).

Within each collection, we pooled cells across samples and calculated Spearman’s $\rho$ between recovered PV UMIs and each of two host measurements, the panel expression score and the fraction of panel genes detected. For partial $\rho$, we ranked the host measurement, PV UMIs, and total host UMIs across cells. We regressed the ranks of the host measurement and the ranks of PV UMIs separately on ranked total host UMIs, then correlated the two sets of residuals. The adjustment uses host UMIs alone. Host UMI recovery depends on capture efficiency and can also change if the amount of host RNA in a cell changes. Cells with zero recovered PV UMIs are plotted at zero. In the fraction-detected plots, vertical jitter separates overlapping observations (**Fig. 6C** and **Fig. S4**).

#### Independent 6-h single-cell RNA-seq experiment (Fig. S1D)

HAP1 cells, in three biological replicates, were dissociated with TrypLE Express, and $2.4 \times 10^6$ cells in 1.2 mL per tube were exposed to mock, PV-UnaG at an MOI of 0.1 or 1, or PV-WT at an MOI of 1 (PFU per cell), with shaking for 30 min. Cells were then plated in 6-well plates in medium with a final 3 mM GuHCl or 50 µg/mL hydantoin. At 6 h after virus addition, cells were detached with TrypLE Express, tagged with Cell Multiplexing Oligos, and pooled into two Chromium inlets of 20,000 live cells each for Single Cell 3' v3 gene-expression and multiplexing libraries. Libraries were sequenced on a NovaSeq X Plus (Illumina) and processed with Cell Ranger multi 8.0.0 against the same human and PV reference. The hydantoin-treated mock yielded 86 cells before filtering and 81 afterward and was excluded from the expression comparison. The 143-cell sample was PV-UnaG at an MOI of 0.1 with hydantoin. Its pellet was lost. For **Fig. S1D**, we calculated mitochondrial UMI percentages from each sample’s filtered feature-barcode matrix before applying our cell-quality cutoffs. The corresponding early plot includes the 17,925 barcodes assigned to a single sample tag (**Fig. S1B**).

#### Bulk RNA sequencing

HAP1 WT and *PVR* KO recipient cells were exposed to PV-WT, mock stock, or cell-free supernatants from producer cells. Producer cells had been electroporated with BiCis-RFPT-eGFP control RNA, pMO (PV-WT genomic RNA), or non-assembling (ΔP1) PV-RLuc replicon RNA, or infected with PV-WT at an MOI of 10. Supernatants from electroporated producer cells were collected at 6 h. Mock stock was a HeLa cell lysate prepared alongside the virus stock without added virus. Untreated recipient cells provided an additional control. Recipients received matched volumes of the corresponding preparations; direct PV-WT exposure was at an MOI of 1. All treatments were performed under serum-free conditions unless otherwise indicated. Samples were collected at 0, 30, and 90 min, with a 60-min collection where available. The 0-min sample was collected immediately after adding the preparation and mixing by inversion. Samples were placed on ice and centrifuged at 300 × g at 4 °C. Pellets were placed directly into DNA/RNA Shield (Zymo Research) according to the manufacturer’s instructions. Plasmidsaurus performed the bulk RNA sequencing. **Table S4** identifies the preparation, producer and recipient genotypes, collection time, and sequencing run for each library.

#### Bulk RNA-seq analysis

##### Read alignment and host gene counts

Read quality was assessed using FastQC (v0.12.1), and reads were quality-filtered using fastp (v0.24.0) with poly-X tail trimming, 3' quality-based tail trimming, a minimum Phred quality score of 15, and a minimum length of 25 bp. Filtered reads were aligned to the human reference genome (GRCh38.p14; NCBI RefSeq assembly GCF_000001405.40) using STAR (v2.7.11) (11) with removal of non-canonical splice junctions and output of unmapped reads, followed by coordinate sorting with samtools (v1.22.1) (12). Reads were deduplicated by UMI using UMIcollapse (v1.1.0) (13). Alignment quality, strand specificity, and read distribution across genomic features were assessed using RSeQC (v5.0.4) and Qualimap (v2.3), with results aggregated using MultiQC (v1.32). Gene-level counts were quantified using featureCounts (Subread v2.1.1) (14) with strand-specific, fractional assignment of multi-mapping reads across exon and 3' UTR features, grouped by gene ID and annotated with gene biotype from the reference GTF. The provider’s gene-level counts were expressed as $\log_2(\text{CPM} + 1)$. The two untreated libraries of each genotype provided the baseline for comparisons within that genotype.

##### Viral reads per million

Reads were additionally processed with nf-core/rnaseq 3.22.2 (Nextflow 25.04.0) (15) against a combined reference of GRCh38.p14 and the poliovirus Mahoney genome (GenBank V01149.1), using the STAR–Salmon route (11, 16). Per-library poliovirus counts reported in **Fig. S5D** are from this second pass; the human gene-level counts used elsewhere are the featureCounts quantification described above. In untreated, mock-stock, and BiCis-supernatant arms, poliovirus reads were <100 reads per million.

#### Library quality and principal component analysis

We retained protein-coding genes that passed filterByExpr in edgeR (17), normalized counts by the trimmed mean of M values (TMM) (18), and expressed them as $\log_2(\text{CPM} + 1)$. We centered expression for each gene and used singular value decomposition for principal component analysis (PCA) of the 80 libraries and 13,112 genes. For each principal component, separate one-way analyses of variance gave the fraction of variation ($\eta^2$) associated with run, genotype, treatment, or collection time. The fractions can overlap when these factors are correlated. We defined library complexity as the provider’s count of distinct molecules after UMI deduplication. We used Spearman’s $\rho$ to assess its association with PC1. Excluding four libraries from incomplete run-2 series left 76 libraries for the time courses, including four untreated references.

#### Sequencing runs and comparison groups

Run 1 contained 22 libraries and run 2 contained 58 (**Table S4**). In the infection-plus-serum series, three technical samples came from one preparation at each time point. Sample a was sequenced in run 1 (four libraries) and samples b and c in run 2 (eight libraries). The untreated references, mock-stock libraries, and pMO-supernatant libraries were sequenced in run 2. The other treatment arms included libraries from both runs. All time points within a given series were sequenced together. A comparison between a run-1 library and its untreated reference therefore also compares runs. Before adjustment, PC1 accounted for 66.3% of total variation (**Fig. S6A**). Sequencing run and, within run 2, library complexity were the principal sources of variation along PC1. Untreated libraries lay at the high-complexity end of run 2, within the range of run 1. Each genotype had two untreated reference libraries. Except for the three technical samples in the infection-plus-serum series, each displayed series had one library per condition and time point. Additional run-2 libraries covered 60 and 90 min for two series, WT cells exposed without serum and *PVR* knockout cells exposed to WT infected-cell supernatant. Each additional series contained fewer than three collection times, so we omitted these four libraries from the time courses. **Fig. 10C and D** and **Fig. S7** show descriptive comparisons.

#### Adjustment for technical variation between libraries

Eight lysates were sequenced two or three times each. We used their 20 libraries to estimate technical variation by RUVs (19), grouping libraries by lysate and fitting one technical factor ($k = 1$) across the 8,483 genes with at least 20 reads in all 80 libraries. The model estimates a technical score for each library and a loading for each gene. We subtracted the product of the score and the loading from $\log_2(\text{CPM} + 1)$, calculating CPM from total counts across all quantified genes. We report corrected values for the 13,568 genes with at least one read in every library. We calculated the correction in Python 3.12.5 (pandas 2.3.3, NumPy 2.2.6) and reproduced the library scores with the RUVs function of RUVSeq 1.38.0 in R 4.4.0.

To test how well the correction performed on a lysate that had not contributed to the fit, we left out one lysate at a time, estimated the correction from the others, and applied it to repeated measurements of the withheld lysate. For each pair of libraries, we calculated the root-mean-square difference in $\log_2(\mathrm{CPM} + 1)$ across the 8,483 genes and plotted it as a fold, 2 raised to the root mean square. **Fig. S6C** compares these pairwise differences before correction, after adjustment for run alone, and after RUVs adjustment. Bars give the median across pairs. The counting-only reference is the same quantity expected from Poisson sampling alone: the square root of the mean over genes of ($1/n_a$ + 1/n_b) divided by the square of the natural logarithm of 2, where $n_a$ and n_b are that gene’s read counts in the two libraries. Among pairs of libraries from the same lysate sequenced in different runs, we observed 21,599 differences of at least twofold before adjustment, 2,251 after adjustment for run alone, and 317 after RUVs adjustment. Sequencing run accounted for 47% of the variation along PC1 before correction and 6% afterward. Corrected PC1 separated the two genotypes (**Fig. S6A and B**). We expressed each corrected profile relative to the untreated mean for its genotype. Time courses with one library per condition and time point are shown without error bars or differential-expression tests.

#### Immediate-early gene expression across preparations

We averaged repeat sequencing measurements of the same lysate. The 68 lysates comprised four untreated samples, 18 samples collected immediately after mixing, and 46 collected later. For each gene, we subtracted the mean corrected $\log_2(\mathrm{CPM} + 1)$ of the two untreated lysates of the same genotype from the treated lysate’s value. We used the external NHLBI Mammalian Immediate Early Genes list (20), drawn from Tullai et al. (21). We matched its 46 symbols exactly to the corrected matrix. Five (*CXCL3*, *FLG*, *GBP1*, *IL6*, and *PLAU*) were absent. Of the 41 present, 40 had a mean untreated raw CPM of at least 1 in each genotype. Only *DUSP6* fell below this cutoff. We retained all 40 regardless of their response. For each lysate, we calculated the median response across the 40 genes and again across the 37 remaining after removal of *FOS*, *JUN*, and *EGR1*. The external list does not include *IER2*. All 18 preparation–recipient combinations had a 90-min collection. We used these medians to describe differences among preparations at this common time. We did not apply statistical tests to these medians.

For **Fig. 11C**, we used PCA to compare the 40-gene profiles at 90 min. Each point represents one preparation–recipient combination. The percentage on each axis gives the fraction of the variation among profiles accounted for by that component. Each combination is represented by one treated lysate, so the comparison is descriptive.

#### Serum-free supernatant virus production

HAP1 WT and *PVR* KO cells were seeded at $4 \times 10^6$ or $8 \times 10^6$ cells per flask, infected with PV-WT at an MOI of 10, washed with 1× PBS (Gibco), and returned to serum-free medium. Supernatants were collected between 2 and 7 h postinfection and quantified by RT-qPCR as described below.

#### Viral genome quantitation by RT-qPCR

Cell-free supernatant was collected at noted time points, and RNA was extracted using the QIAamp Viral RNA Mini kit (QIAGEN) according to the manufacturer's protocol. Equal volumes of supernatant RNA were quantified relative to a full-genome PV RNA standard curve of known concentration. RT-qPCR was performed with the Taqman Fast Virus 1-step Master Mix (4x, ThermoFisher) and a panEntero primer–probe set (forward, 5'-GCGATTGTCACCATWAGCAGYCA-3'; reverse, 5'-GGCCCCTGAATGCGGCTAATCC-3'; probe, 5’-CCGACTACT-(ZEN)-TTGGGWGTCCGTGT-3’, 5' SUN, internal ZEN and 3' Iowa

Black FQ; read in the VIC channel) on a QuantStudio 5 system (Applied Biosystems) in a 96-well 0.2-mL block, with ROX as the passive reference. Fast cycling conditions were used in accordance with the master mix manufacturer’s recommendation. Quantification cycles (Ct) were called by the relative-threshold (Crt) method. Each supernatant was assayed in technical triplicate alongside no-template controls and a dilution series of the PV RNA standard. Copy numbers were interpolated from the standard curve. The two most dilute standards amplified within the range of the no-template controls (Ct 35.0–35.5). We therefore fitted the standard curve to the four higher levels (efficiency, 89–98%, $R^2$ = 0.997–0.999). Including all six levels gave efficiencies above 125% and inflated estimates near the detection limit. We classified wells with Ct ≥ 35 as below detection. For display in **Fig. S5A**, we placed these supernatants at the copies per milliliter corresponding to Ct 35. PV RNA genome equivalents per mL of supernatant were calculated from the interpolated quantity, the 140 µL of supernatant extracted, the 60 µL elution volume, and the 5 µL of RNA carried into each reaction.

#### Immediate-early gene expression by RT-qPCR

HAP1 WT and *PVR* KO cells at passage 2 after thaw were resuspended at $5 \times 10^5$ cells in 1 mL of medium per condition and rotated at 37 °C. Cells received PV-WT (stock DAD P4, $1 \times 10^8$ PFU/mL) at an MOI of 1 or a medium change alone (mock). GuHCl was present at 3 mM in every condition, including mock. Samples were collected at 0, 15, 30, 60, 90, and 120 min, with one experiment also sampled at 240 min. Three independent experiments were performed on 24 October, 31 October, and 10 November 2025 using separate thaws of the same frozen stock. An earlier trial at passage 11 was excluded.

Total RNA was extracted with the RNeasy Mini Kit (QIAGEN, cat. 74104), including on-column DNase digestion with the RNase-Free DNase Set (QIAGEN). One-step RT-qPCR was performed in 25 µL reactions containing 6.25 µL of TaqMan Fast Virus 1-Step Master Mix (4×, ThermoFisher), 1.25 µL of each 20× assay and 5 µL of undiluted RNA, so input was equal by volume rather than by mass. *FOS* and *EGR1* were detected with TaqMan gene expression assays (ThermoFisher; *FOS* Hs04194186_s1, *EGR1* Hs00152928_m1) and *HPRT1* with the Human *HPRT1* (HGPRT) Endogenous Control (VIC/MGB probe, primer limited; Applied Biosystems, cat. 4326321E). The *EGR1* assay spans an exon–exon junction; the *FOS* assay lies within a single exon and can also detect residual genomic DNA. Assays were duplexed, *FOS* (FAM) with *HPRT1* (VIC) and *EGR1* (FAM) with the panEntero primer–probe set (VIC) described above. Each sample was run in four wells, two per duplex, giving two technical readings per sample and target. Plates were run on a QuantStudio 5 system with ROX as the passive reference, in standard or fast cycling mode as recommended for the master mix, with automatic baseline and threshold determination; no wells were omitted. Ct values were exported and all comparisons were made outside the instrument software. Across the five plates of the three experiments, the median standard deviation between technical duplicates was 0.07 Ct for *FOS* and *EGR1* and 0.09 Ct across all four targets, with a 90th percentile of 0.31 Ct.

We averaged technical duplicates within each sample. Within each experiment, we pooled mock *Ct* values across collection times, including the 0-min mock, to obtain a reference for each gene and genotype. We subtracted the sample *Ct* from the mean mock *Ct*. A positive difference indicates more target RNA signal per equal volume of sample

RNA. We used no reference-gene or $\Delta\Delta Ct$ normalization. The main-text time courses omit the 0-min measurements.

At 60 min, the three independent experiments supplied one induction value each for each gene and genotype. We used four two-sided one-sample $t$ tests (2 degrees of freedom) to ask whether mean induction differed from zero, the value expected for a sample with the same $Ct$ as mock. We also tested whether induction differed between genotypes. For each gene we paired the WT and knockout values from the same experiment and tested whether the mean paired difference was zero. **Fig. 10E and F** give the means and 95% confidence intervals. The six $P$ values are unadjusted.

#### Single-cell infection assay

Single-cell infection assays used the PDMS devices described previously (22, 23). Each device was fabricated in the laboratory by soft lithography and contained microwell, flow, and pneumatic control layers. HAP1 WT or *FOS* KO cells were infected in suspension with PV-eGFPpv at 5 PFU/cell and loaded into the device. Pressurizing the water-filled control layer sealed the wells, isolating cells and preventing spread between wells. Bright-field and fluorescence images were acquired with a 10× objective every 30 min from 3 to 24 h postinfection. Cells were unstained.

A custom MATLAB script extracted the reporter fluorescence of each cell and the background fluorescence in its well (22, 23). We calculated normalized fluorescence intensity (NFI) as (cell intensity − intensity of the same pixels at 0 h) divided by 5, where 5 is a fixed background factor. NFI is in raw GFP intensity units/5. From each trajectory we determined the time to first detectable reporter fluorescence, peak fluorescence, slope at half-maximum fluorescence, and time from first detection to peak. We conducted two independent experiments. The one shown in **Fig. 12D–I** comprised 529 WT and 451 *FOS* knockout cells. Reporter onset was the first 30-min image fluorescence is detected. Slope at half-maximum was the secant between the first crossings of the trace with the half-maximum plus and minus 2 units, on a 0.01-h grid.

For each of the four measurements in **Fig. 12I**, we compared the two genotype means with a two-sided unpaired Welch $t$ test, which allows the groups to have different variances. Each cell contributes one observation. We report the mean and standard deviation for each genotype and the unadjusted $P$ value for each comparison. The tests describe the cells in the displayed experiment.

#### Virus multiplication assay

WT and *FOS* KO HAP1 cells were infected with PV-WT at an MOI of 10. After a 30-min adsorption, the inoculum was removed, cells were washed, and fresh complete medium (IMDM with 10% FBS and 1% penicillin–streptomycin) was added. Cells and culture supernatants were collected at 6 h after completion of adsorption. Lysates were clarified by centrifugation and titrated by plaque assay on HeLa monolayers. We expressed titers as plaque-forming units per milliliter. **Fig. 12B** shows three independent biological replicates per genotype.

#### Luciferase-based subgenomic replicon assay

Assays were performed as described previously (1). HAP1 WT and *FOS* KO cells were electroporated with 5 µg of in vitro-transcribed PV replicon RNA (PV-RLuc, in which the firefly luciferase gene replaces the P1 region of the viral genome) using a Gene Pulser Xcell

Electroporation System (Bio-Rad) and maintained in complete growth medium. At the indicated times post-electroporation, cells were harvested and lysed in 100 µL of 1× Cell Culture Lysis Reagent (CCLR; Promega). Firefly luciferase activity was measured following addition of an equal volume of Promega firefly luciferase substrate and used to monitor replicon reporter expression using a BioTek (Agilent Technologies) plate reader. **Fig. 12A** reports firefly luciferase activity in relative light units (RLU). *FOS* KO cells were analyzed with or without 3 mM GuHCl. In GuHCl-treated *FOS* KO cells, luciferase signal reflects translation of the input RNA without genome replication. Activity was reported as raw RLU without total-protein normalization. One representative experiment of three independent experiments is shown.

#### Lactate dehydrogenase assay

Lactate dehydrogenase release into the supernatant preparations was measured with the CyQUANT LDH Cytotoxicity Assay (Invitrogen) in its fluorescent format, according to the manufacturer's protocol. Plates were read on a Synergy H1 reader (BioTek) with Gen5 v3.11.19 as a fluorescence endpoint measurement (excitation 560 nm, emission 590 nm; top optics, gain 100, read height 7 mm, 10 instrument readings averaged within each assay well) following a 5 s linear shake, at 25 °C. Each supernatant preparation was assayed alongside the kit's positive control, the HeLa mock stock, the PV-WT stock, and a 1:5 dilution of the PV-WT stock. The reported fluorescence values include background because the assay did not include a medium-only blank. **Fig. S5C** shows three separate assay wells per preparation. Each point is the mean of 10 instrument readings from that well.

#### Transmission electron microscopy

WT and *FOS* KO HAP1 cells were infected with PV-WT at an MOI of 10, treated with 50 µg/mL hydantoin where indicated, fixed at 6 h post-infection, and processed for TEM as described previously (24, 25). Briefly, cells were harvested, fixed with 1% glutaraldehyde, and washed twice with 0.1 M cacodylate (Electron Microscopy Sciences) for 5 min each. Samples were then incubated in 1% reduced osmium tetroxide containing 1% potassium ferricyanide in 0.1 M cacodylate for 60 min in the dark, with one solution exchange, followed by two washes with 0.1 M cacodylate. En bloc staining was performed with 3% uranyl acetate in 50% ethanol for 60 min in the dark. Samples were dehydrated through a graded ethanol series (50%, 70%, 95%, and 100%; 5–10 min per step), followed by 100% acetonitrile, and embedded in 100% Epon overnight at 65 °C. Ultrathin sections (60–90 nm) were cut using an ultramicrotome equipped with a diamond knife (DiATOME) and mounted on copper grids (Electron Microscopy Sciences). Sections were stained with 2% uranyl acetate in 50% ethanol, followed by lead citrate for 12 min. Grids were washed with water and dried thoroughly. We acquired images with an FEI Tecnai G2 Spirit BioTwin transmission electron microscope at the Penn State Microscopy Core Facility. **Fig. 13** shows representative membrane profiles from WT and *FOS* knockout cells. At least five cells were fully imaged per genotype. For each experiment, one grid was assessed per genotype. The images were compared qualitatively. The TEM analysis was performed in one independent experiment, representative images are shown.

#### Assessment of inoculum reporting in enterovirus RNA-seq studies

We examined 41 enterovirus RNA-seq studies identified in a targeted PubMed search (**Table S5**). We matched records to publications using identifiers, study design, and reported findings. For each study, we examined the article, its supplements, and any method it explicitly cited. We asked whether a reader could identify both the producer system and the material harvested for the RNA-profiling experiment. We counted a description as complete if the article or its cited method supplied both details. Naming a strain, supplier, titer, or recipient alone did not meet that criterion. We counted a control as matched if the authors documented giving the RNA-profiled comparison group comparable material from virus-free producer cells. The full denominator of 41 includes the clinical cohort and eight records whose methods could not be verified. The assessable denominator of 32 includes only experimental studies whose available methods permitted classification. We report counts and rounded percentages for this collection.

#### Data availability

The sequencing data reported here are deposited in the NCBI Gene Expression Omnibus: the single-cell RNA sequencing data as series GSE358447 and the bulk RNA sequencing data as series GSE358446. Processed count matrices accompany each series. Both series are held private until publication. [For peer review, to be removed before publication: reviewers may access GSE358447 at https://www.ncbi.nlm.nih.gov/geo/query/acc.cgi?acc=GSE358447 with the token ahezwygsjxmxlcb, and GSE358446 at https://www.ncbi.nlm.nih.gov/geo/query/acc.cgi?acc=GSE358446 with the token qdszuasufxmfdqf.] Analysis code is available at https://github.com/jrniels/nielsen2026-poliovirus-hap1.
